# Increasing overall reward induces confidence – accuracy dissociations in reinforcement learning without biased confidence computations

**DOI:** 10.64898/2026.12.22.776092

**Authors:** Alexandre Lietard, Kobe Desender

**Affiliations:** Brain & Cognition, KU Leuven, Belgium

**Author notes:** **Corresponding author:** Alexandre Lietard Brain and Cognition KU Leuven Tiensestraat 102, 3000 Leuven Belgium.

## Abstract

Confidence judgments reflect individuals’ estimates of their own accuracy. In perceptual decision-making, while confidence is generally aligned with accuracy, several studies have demonstrated that confidence can consistently dissociate from accuracy. One effective way to induce such dissociation is through an overall-strength manipulation, whereby the amount of evidence supporting both choice options is increased while their relative difference remains constant, a phenomenon sometimes referred to as positive evidence bias. This manipulation selectively increases confidence without improving objective accuracy. Here, we investigated whether this overall-strength effect generalizes to reinforcement learning. To this end, we developed a two-armed bandit task in which overall reward magnitude was manipulated while the relative difference between options was held constant. As predicted, increasing overall reward magnitude selectively increased confidence while leaving task performance largely unaffected. Surprisingly, computational modeling revealed that this dissociation can emerge in the absence of underlying biased confidence computations. Instead, our modeling works pointed towards participants having an inaccurate representation of the environment as origin of the effect. A second pre-registered experiment provided further evidence for this interpretation. Together, these findings demonstrate that the overall-strength effect extends beyond perceptual decision-making, and can also be found in reinforcement learning scenarios. Furthermore, our work highlights the importance of distinguishing between behavioral signatures and the underlying computational mechanisms that give rise to them.

## Introduction

Being able to monitor and evaluate one’s own decisions is crucial for adaptive behavior. Metacognitive monitoring typically generates a feeling of confidence, defined as the subjective estimate of the probability of being correct when making a decision (Pouget et al., 2016). It is a key metacognitive signal that guides decision-making and adaptive behavior across domains, including perception (Mamassian, 2016), memory (Callaway et al., 2024), and reinforcement learning (Ben Yehuda et al., 2025). A wealth of studies in perceptual decision-making found that decision confidence aligns well with objective performance, such that people usually report higher confidence for correct than for error trials (Sanders et al., 2016). However, the discovery of several systematic deviations between confidence and accuracy has questioned whether confidence is a reliable proxy for accuracy (Shekhar & Rahnev, 2021).

One of the most effective ways to induce dissociations between confidence and accuracy is via an overall-strength manipulation (Rahnev, 2026). In scenarios where participants have to make binary decisions between two alternatives, the amount of evidence for each response option can be increased while keeping their relative difference similar. As the relative difference is constant, it is typically observed that this increase does not affect accuracy. Yet, confidence has been found to be higher for conditions with increased overall evidence, thus creating a systematic dissociation between confidence and accuracy (Gao et al., 2025; Koizumi et al., 2015; Rollwage et al., 2020). The ability to experimentally dissociate confidence from accuracy has proven highly instrumental in isolating the mechanisms underlying metacognitive monitoring and control (Desender et al., 2018). Without such a dissociation, any influence of confidence on adaptive behaviour is difficult to distinguish from other variables. For example, Rollwage et al. (2020) used an overall-strength manipulation to show that confidence drives a neural confirmation bias. Given the substantial insight achieved about perceptual metacognition by relying on these dissociations, it would be highly fruitful if similar experimental manipulations exist outside the domain of perception.

One domain in which confidence is often cited as playing an important role is value-based decision-making (Frömer et al., 2021) and reinforcement learning (Ben Yehuda et al., 2025; Boldt et al., 2019; Comay et al., 2026). Compared to perception, reinforcement learning requires an observer to choose between different options solely based on previously obtained rewards, which requires trading off between what the agent believes to be the best option (exploitation) while still making sure that another option is not better (exploration). There is growing interest in the role of metacognitive control in reinforcement learning, for example investigating whether confidence modulates the exploration-exploitation trade-off (Boldt et al., 2019; Comay et al., 2026; Desender & Verguts, 2024). However, given that these studies typically do not experimentally dissociate confidence from accuracy, the precise interpretation of their findings remains unclear. Therefore, in the current work we set out to investigate whether an overall-strength manipulation analogous to that observed in perceptual decision-making can be found in a reinforcement learning context (see Ting et al., 2020 for a similar dissociation based on valence bias). In binary perceptual decision-making experiments, the overall-strength manipulation can be produced by increasing the amount of evidence for both options (while keeping their relative differences the same). Similarly, we reasoned that in the context of reinforcement learning one can increase the overall reward for both choice options while keeping their relative difference the same. We hypothesized that this manipulation would leave accuracy unaffected but selectively increase confidence.

Beyond testing whether the overall-strength effect generalizes to reinforcement learning, our novel experimental manipulation also provides an opportunity to investigate the computations underlying confidence judgments in reinforcement learning. In perceptual decision-making, researchers have speculated that this overall-strength effect is the result of biased computation of confidence. Specifically, whereas for choices people are thought to take into account evidence for both choice options, it is proposed that the computation of confidence depends solely on choice-congruent evidence (Maniscalco et al., 2016; Zylberberg et al., 2012). Likewise, an overall strength manipulation selectively affecting confidence in reinforcement learning could shed light on the computational mechanisms underlying confidence judgments (for related research see Salem-Garcia et al., 2023; Comay et al., 2026; Sun et al., 2025).

In sum, the aim of the current study is twofold: first, testing whether an overall-strength effect can be found in reinforcement learning, and second, testing whether or not such effect implies choice-congruent computation of confidence.

## Experiment 1

### Methods

#### Statement of openness

This study was pre-registered on the Open Science Framework (OSF) platform: https://doi.org/10.17605/OSF.IO/YDW6M. The pre-registration contains the experimental design, hypotheses, and analysis plan. Deviation from the pre-registered plan are listed in the additional document following Willroth & Atherton (2024) recommendations (Table S1). The computational modeling plan was not pre-registered. The manuscript was written using Quarto in order to ensure the computational reproducibility of the results. The analyses were performed using R version 4.4.1 (R Core Team, 2024).

#### Participants

Fifty participants took part in return for course credit. In addition, it was indicated that the three participants with the highest sum of rewards were also gratified by a €10 voucher. As pre-registered, data were excluded from participants who did not show a significant difference in confidence between correct and incorrect trials (*N* = 1). No participants were excluded based on their performance on the learning task. Although not pre-registered, data from one participant were removed because they reported changing the order of the confidence scale during the experiment. Our final sample thus comprises 48 participants (*M_age_* = 18.7, *SD_age_* = 1.2, 41 women, 45 right-handed). This study was approved by the local ethics committee of KU Leuven (SMEC G-2024-8470).

#### Task

Participants completed a gamified two-armed bandit task implemented in Python (3.10.6) using the PsychoPy package (v2024.2.1). The goal was to maximize the number of fruits collected given that one of the two fields yielded the higher average reward. As shown in Figure 1, each trial began with a fixation cross shown for 500 ms, after which participants selected the left or right field, by pressing “d” or “f”, respectively, on a standard AZERTY keyboard using the middle or index finger of their left hand. They then rated their confidence in having chosen the better of the two fields on a four-point Likert scale (1 = “Guessing”, 4 = “Very confident”) using their right hand, by pressing one of four keys (“u” = 1, “i” = 2, “o” = 3, or “p” = 4), with each finger assigned to a single key (apart from the thumb). The confidence scale order was reversed for half of the participants. Following the confidence judgment, the reward (i.e., the number of fruits harvested) associated with the chosen field was displayed for one second on the corresponding side of the screen. Finally, the intertrial-interval lasted 500ms.

**Figure 1:**
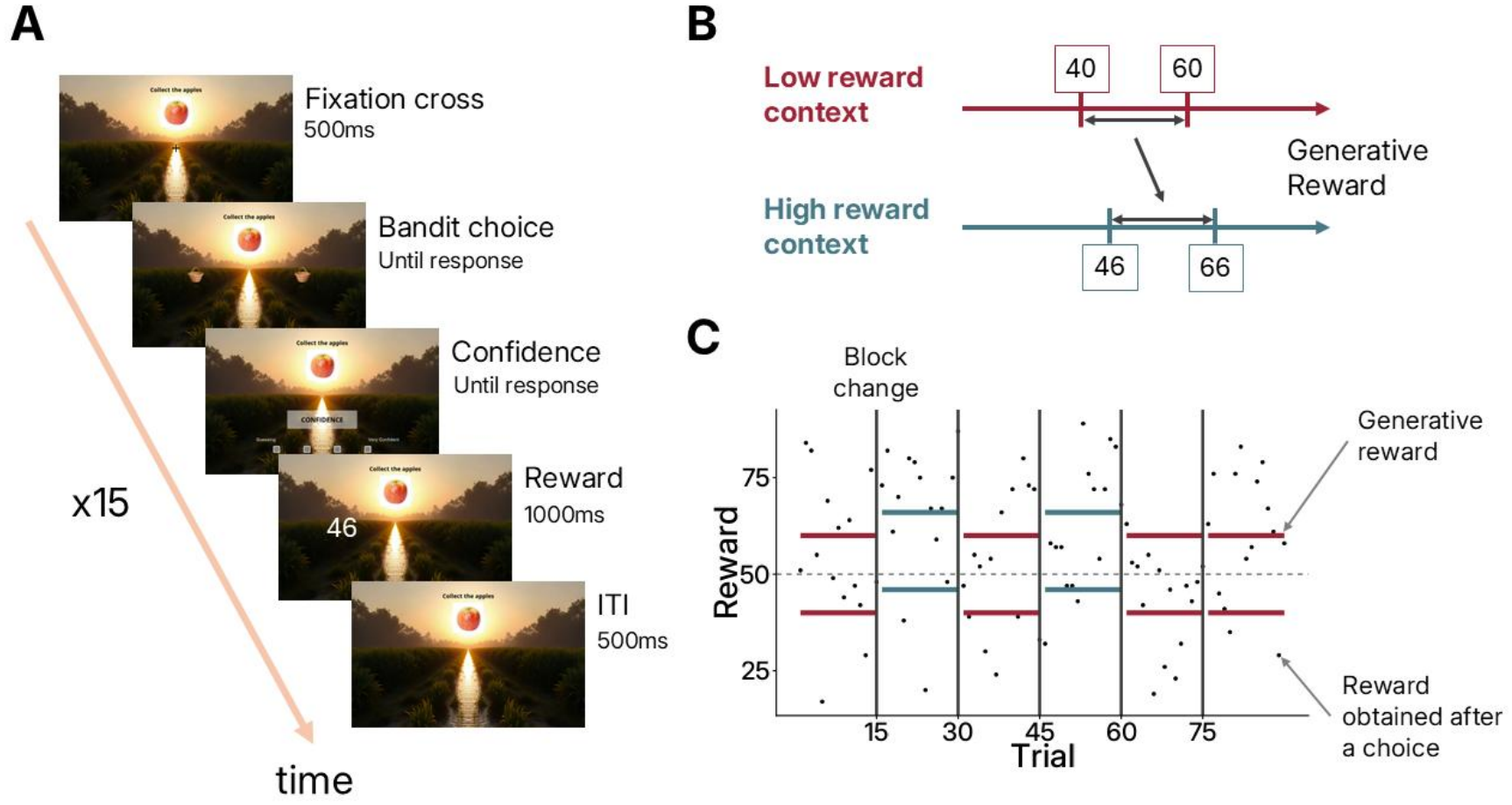
Experimental design. **A.** Each trial started with a fixation cross, followed by the presentation of two fields. Participants selected one of the two fields and then rated their confidence in having chosen the better option. The reward associated with the chosen field was then displayed, followed by an intertrial interval. **B.** The experiment featured a low reward context, where the generative reward averages were 40 and 60, and a high reward context, where the generative reward averages were 46 and 66. Trial-level rewards were drawn from a gaussian distribution with a standard deviation of 14. **C.** Example reward outcomes for six out of 40 learning blocks. Each learning block of 15 trials was associated with a different fruit and pseudo-randomly assigned to one of the two reward conditions.

For each field, trial-level rewards were sampled from a Gaussian distribution. One option was always associated with a low mean reward (below 50), whereas the other was associated with a high mean reward (above 50). Both reward distributions had the same standard deviation (SD = 14). Participants were informed that the expected rewards would range between 20 and 80, with one option below 50 and the other above 50, encouraging them to anchor the global average reward at 50. Reward context was a within-subject factor. In the low reward context, the low option had a mean of 40 and the high option had a mean of 60, whereas in the high reward context, the low option had a mean of 46 and the high option had a mean of 66. Participants were not informed about the reward context manipulation.

#### Procedure

The experiment started with a first training phase involving only the bandit task (two learning blocks of eight trials), followed by second training phase in which confidence judgments were added (one learning block of eight trials). After both training phases, participants answered four different questions about the task to ensure they had understood the instructions.

The experiment comprised 40 learning blocks (i.e. 40 different fruits) of 15 trials with an equal number of high and low reward contexts. Learning blocks from the two reward context conditions were presented in a pseudo-random order, with no more than three consecutive learning blocks from the same condition. Each learning block was associated with one of 40 fruit images selected at random. The corresponding fruit was displayed on top of the screen. Participants were given a short break every four learning blocks, during which they received a summary of the fruits harvested over the preceding learning blocks. At the end of the experiment, participants were asked by the experimenter whether they had noticed that in some learning blocks rewards were slightly higher on average. Five participants reported noticing the reward context manipulation. Finally, participants were debriefed about the purpose of the study.

### Computational modeling

#### Bandit choice

##### Model space

Our computational model assumes that participants update their internal estimates of option values based on the rewards they receive. On each trial, a prediction error (*PE*) is computed as the difference between the obtained reward (*r_t_*) and the expected value of the chosen option *c* at trial *t*, *Q_t_*(*c*), *PE* = *r_t_* − *Q_t_*(*c*). Given that (1) participants are aware of the anti-correlated nature of the two options and (2) it is described in the literature that participants tend to update more when the prediction error is positive than when it is negative (i.e. confirmatory bias Palminteri et al., 2017), we considered a model with separate learning rates for positive and negative prediction errors, as well as distinct learning rates for chosen and unchosen options. We assumed that participants update the value of the unchosen option in the opposite direction using the same PE:

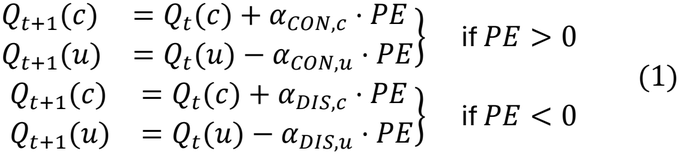

where *c* denotes the chosen option, *u* the unchosen option, and *CON* and *DIS* refer to the learning rates for confirmatory and disconfirmatory situations, respectively. Learning rates were bounded between 0 and 1. The reward was divided by 100 to ensure meaningful priors. The model was initialized with *Q*_1_(*c*) = *Q*_1_(*u*) = 0.5.

Choice probabilities were modeled using a softmax decision rule. The probability of selecting action (*a_c_*) was given by a softmax function parameterized by the inverse temperature (*β* ∈ [0,40]):

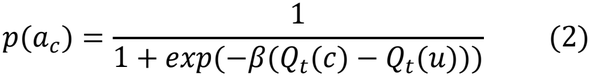

A heuristic strategy to solve the current task would be to adopt a simple Win–Stay Lose–Shift (WSLS) strategy. This heuristic assumes that, following a win (i.e. *r_t_*_−1_ > 50), participants are more likely to repeat the same choice, whereas following a loss (i.e., *r_t_*_−1_ < 50), they are more likely to switch to the alternative option. Participants using such heuristic strategy for choices cannot compute confidence based on latent Q values (i.e. since they are not relying on Q values for their choices), thus we implemented a WSLS model in order to identify and exclude participants not using value learning to solve the task. The WSLS model includes two free parameters (both assigned a Beta(1,1) prior): the probability of staying after a win and the probability of switching after a loss. Given the choice made on the previous trial, (*a_t_*_−1_), the probability of repeating that choice on trial (t) (*p*(*a_t_* = *a_t_*_−1_)) is given by:

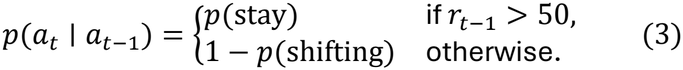

Participants whose behavior was best explained by the WSLS model were excluded from subsequent analyses, as this heuristic does not rely on reinforcement learning and therefore does not provide meaningful estimates of latent Q-values.

##### Model fitting

We modeled the trial-level bandit choice by minimizing the negative log-posterior probability (LPP) of the observed choices with differential evolution optimization using the *DEoptim* package (Ardia et al., 2011):

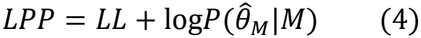

where *LL* is the log-likelihood and 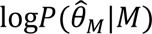 is the log prior probability of the estimated parameters 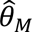 given the model *M*. The optimization algorithm ran for at most 1000 iterations, and stopped earlier if 100 iterations did not lead to an improvement in the fit (default values of *DEoptim* package for relative convergence). For each combination of participant and model, we ran the optimization procedure 10 times with a random unique seed and selected the combination of parameters that led to the lowest negative LPP. The minimization procedure included theoretical prior for the learning rates, following Beta(1.1,1.1), and for the inverse temperature, following Gamma(1.2,5) (Daw et al., 2011).

##### Model comparison

Model comparison was done using the Laplace Approximation of the Model Evidence (LAME):

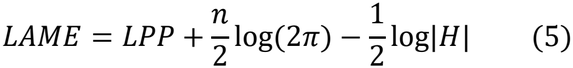

where *n* is the number of free parameters and |*H*| is the determinant of the Hessian matrix of the LPP function obtained numerically. The use of LAME was motivated by the need to account for the prior. For each participant, the model with the highest LAME value was considered the best-fitting model. The LAME was also used as a metric for a Bayesian Model Comparison (BMC) to ensure that the reinforcement learning model was also dominant at the population level (Rigoux et al., 2014). The BMC computes the protected exceedance probability, which is the probability that a model is more frequent than any other model given the data, beyond what would be expected by chance. This probability was computing using the R package *dynConfiR* (Sebastian Hellmann & Manuel Rausch, 2025). Model recovery analysis shows that our model comparison was able to efficiently dissociate a WSLS heuristic strategy from a reinforcement learning strategy (see Figure S4). Parameter recovery analysis also showed very good performance for both the reinforcement learning model Figure S5 and the WSLS model Figure S6, indicated by a high correlation between true parameters and the estimated parameters (average correlation: *r̅* = .91, *SD* = 0.04).

### Confidence modeling

Theoretically, we can assume that the latent confidence variable *V_conf_* depends on the difference between the chosen and unchosen option values (i.e. the *difference model*, in which *V_conf_* = *Q_t_*(*c*) − *Q_t_*(*u*)), or on the value of the chosen option only (i.e. the *choice-congruent model*, in which *V_conf_* = *Q_t_*(*c*)). Given that in our empirical data confidence was reported on a four-point scale, three threshold parameters were estimated which discretized the latent confidence variable *V_conf_* into four confidence categories. The thresholds were fitted by minimizing the sum of squared differences between the predicted and observed confidence ratings. As for the bandit choice model, the fitting procedure was repeated 10 times with unique random seeds, and the solution with the lowest error was retained.

To compare the two models, we used the Bayesian Information Criterion (BIC) for residual sum of squares as a metric:

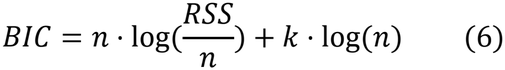

where *n* is the number of observations, *k* is the number of free parameters and *RSS* is the residual sum of squares. The model with the lowest BIC is considered as the best model. Furthermore, the BIC was used as the metric for the BMC. Model recovery Figure S7 and parameter recovery Section S1 analysis showed that our analyses were sensitive to detect the underlying model based on the Q-values.

#### Analysis

We started by testing the average difference of confidence and accuracy using paired t-tests between the two contexts. Our pre-registered hypothesis states that according to the overall-strength effect in perceptual decision-making, we should observe an increase in confidence but not accuracy. We then examined how the effect evolved across trials using mixed-effects models. For the effect of trial on the reward context, we anticipated that confidence at the end of the learning block would reach a ceiling irrespective of the condition, which would reduce the difference between high and low reward context for the confidence judgment (i.e., a negative interaction). Concerning accuracy, we were not expecting any effect involving reward context.

The mixed-effect models were fitted using the lme4 package in R (Bates et al., 2015). We employed a maximal random-effects structure (Barr et al., 2013). When models failed to converge or produced singular fits, we first removed the correlations among random effects. If convergence issues persisted, we sequentially removed the random-effects terms with the smallest estimated variance until a satisfactory model fit was obtained. Initial linear mixed-effects models showed poor model diagnostics for the influence of reward context and trial on confidence, including violations of model assumptions and autocorrelation in the residuals. To account for the bounded nature of the confidence measure, we therefore fitted a beta mixed-effects model with a confidence rescale from 0 to 1. Furthermore, whenever trial was included as predictor in a model, we used an autocorrelation structure AR(1) to account for the temporal dependencies in the residuals (using glmmTMB, Brooks et al., 2017).

To precisely characterize the temporal dynamics of the reward context effect, we pre-registered an exploratory analysis. Specifically, we ran a cluster-based permutation test of the effect of reward context across trials within a field. A cluster was defined as a sequence of n consecutive time points (*n* ≥ 1) for which the difference between the high- and low-reward contexts was statistically significant (*p* < .05) and had the same sign. We followed the procedure described by Maris & Oostenveld (2007) to assess the significance of the clusters while controlling the family-wise Type I error rate. We performed 10000 permutations to generate the null distribution.

## Results

### Planned model-free analyses

We first tested whether we extended the overall-strength effect into the domain of reinforcement learning. As expected, despite no significant difference for accuracy, *b* = 0.01, *t*(47) = 1.48, *p* = .15, CI95%[-0.004; 0.03], confidence was indeed significantly higher in the high-reward context than in the low-reward reward context, *b* = 0.18, *t*(47) = 8.05, *p* < .001, CI95%[0.13; 0.22]. The positive confidence difference was highly consistent, with a positive slope observed in 45 out of 48 participants.

We next investigated how the overall-strength effect evolved throughout the learning process. We observed that the effect of reward context on confidence increased as a function of the trial (instead of decreased as pre-registered), *b* = 0.03, *z* = 5.36, *p* < .001, CI95%[0.02; 0.03]. A cluster-based permutation test revealed that the effect of reward context on confidence was significant from trial three until the end of the learning block (i.e. trial 15). For accuracy, different from the simple t-test reported earlier which ignores temporal dynamics, a positive significant interaction between reward context and trial was found, *b* = 0.08, *z* = 5.89, *p* < .001, CI95%[0.06; 0.11], indicating that a difference in accuracy between the two reward contexts did appear over the course of the trial. A cluster-based permutation analysis revealed that this difference arises at the end of the learning block, but much later compared to confidence, only from trial 11 to trial 15.

Given that both confidence and accuracy were (to some extent) sensitive to the reward context, we verified that the differences in confidence as a function of reward context remained significant after including accuracy as a predictor in the model (main effect of reward context: *b* = 0.16, *t*(46) = 8.29, *p* < .001, CI95%[0.12; 0.2], and the interaction effect between reward context and trial, *b* = 0.02, *z* = 4.91, *p* < .001, CI95%[0.01; 0.03]). We also ruled out that the observed dissociation was due to a speed accuracy trade-off Section S2. In sum, our results demonstrate that the effect of reward context on confidence is robust and independent of changes in accuracy or reaction time. We conclude thus that the overall-strength effect, previously observed in perceptual metacognition, generalizes to another domain namely reinforcement learning.

### Modeling

#### Bandit choice

Next we turned towards computational modeling of the choice data. The reinforcement learning was strongly favored by the model comparison (Figure S12A-B), indicating that most participants do not rely on a heuristic strategy. Data was excluded from participants whose data were best explained by the WSLS model (n = 1) or because of an indefinite hessian matrix (n = 1). For the remainder of the participants, data were well explained by our five-parameter model. We replicated both learning rate asymmetries seen in previous literature (Figure S12E-F): participants exhibited higher learning rates for confirmatory (*PE* > 0) than for disconfirmatory (*PE* < 0) situations, *b* = 0.16, *t*(45) = 4.2, *p* < .001, CI95%[0.08; 0.23], and higher learning rates for the chosen than for the unchosen option, *b* = 0.1, *t*(45) = 4.97, *p* < .001, CI95%[0.06; 0.14]. The model predictions closely matched participants behavior, both qualitatively as it can be seen in Figure 2C, but also quantitatively with a strong linear correlation between model-predicted and empirically observed average accuracy, *r*(44) = 0.87, *p* < .001, CI95%[0.77; 0.93] (Figure S12C). As seen in the Figure 2A, the model does predict a small but significant higher average accuracy in the high context compared to the low context, *b* = 0.03, *t*(45) = 3.49, *p* = .001, CI95%[0.01; 0.05], while this effect was not significant in empirical data. Simulations showed that this effect was present across a wide range of parameters Figure S2. We confirmed that this discrepancy was not explained by a perseveration bias on the last choice Figure S13.

**Figure 2:**
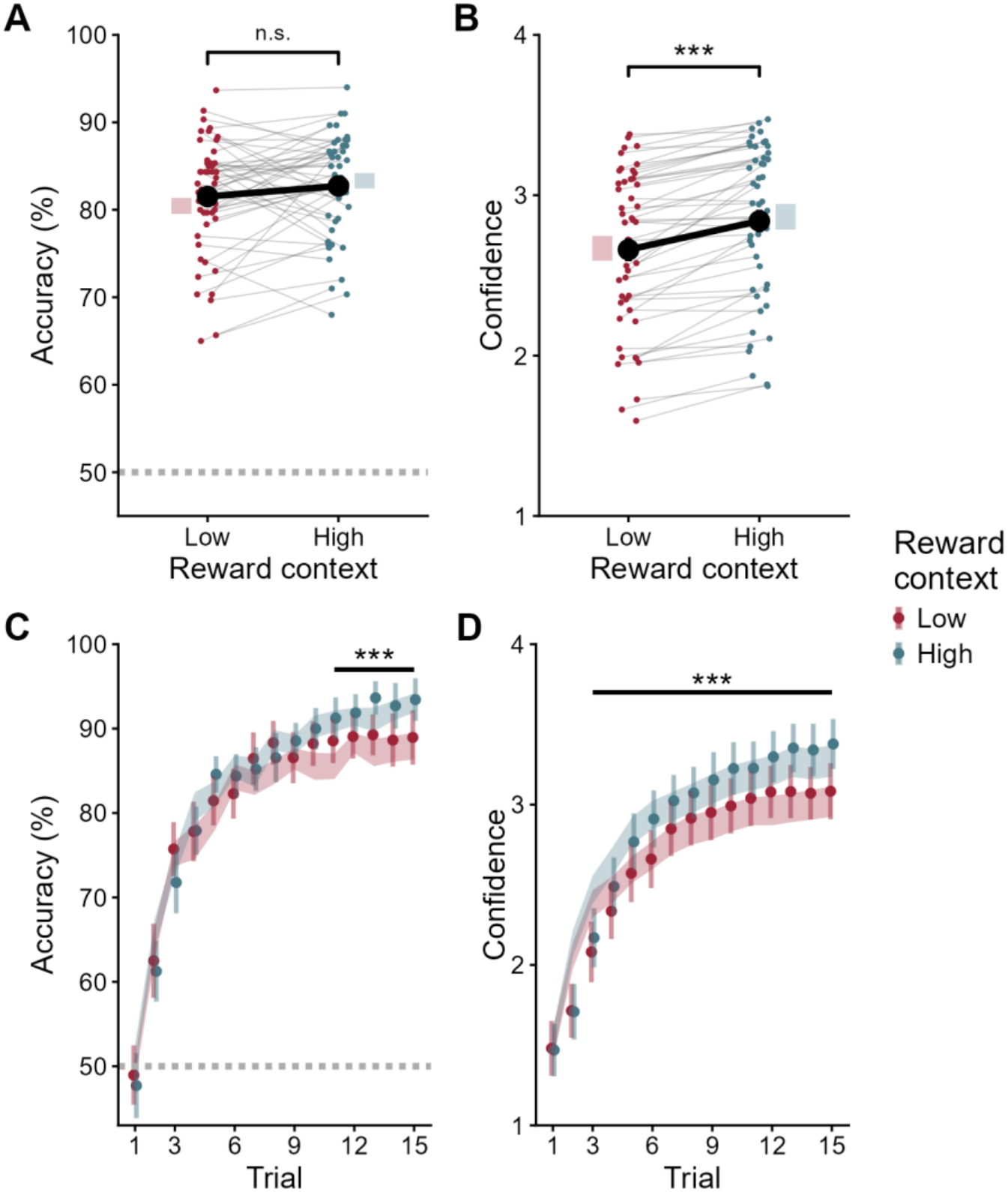
Confidence dissociates from accuracy: **(A)** Mean choice accuracy does not differ significantly between reward contexts, whereas **(B)** mean choice confidence is significantly higher in the high-reward context than in the low-reward context. However, temporal analyses revealed that **(C)** choice accuracy does differ between reward contexts toward the end of the learning block. The effect is still different than confidence **(D)**, where the difference in choice confidence between contexts spans across most of the learning block. In panel A-B, each dot represents an individual participant. Black circles indicate the across-participant mean. In panel C-D, each dot represents the across-participant mean for a given context and trial. Error bars indicate standard errors. Shaded areas represent predictions from the winning model, with the standard error of the mean. Gray dashed lines in panels A and C indicate chance-level performance. Black horizontal lines in panels C and D indicate the onset of trial-wise clusters reaching statistical significance. Statistical significance is indicated by * p < .05, ** p < .01, and *** p < .001.

#### Modeling confidence judgments

To model confidence, we extracted (latent) single-trial Q-values using the best fitting parameters, and then computed a confidence variable following two possible rules: the difference between the chosen and the unchosen option, *V_conf_* = *Q_t_*(*c*) − *Q_t_*(*u*), and the value of the chosen option, *V_conf_* = *Q_t_*(*c*). Given that we obtained a dissociation between confidence and accuracy in our empirical data, we expected the choice-congruent model to provide a better fit than the difference model. Surprisingly, inspection of Figure 3A revealed that in fact both models were able to capture the effect of reward context on confidence quite well. Indeed, similar to the empirical data, the difference model predicted a difference between the two reward contexts, *b* = 0.19, *t*(45) = 8.7, *p* < .001, CI95%[0.15; 0.24].

**Figure 3:**
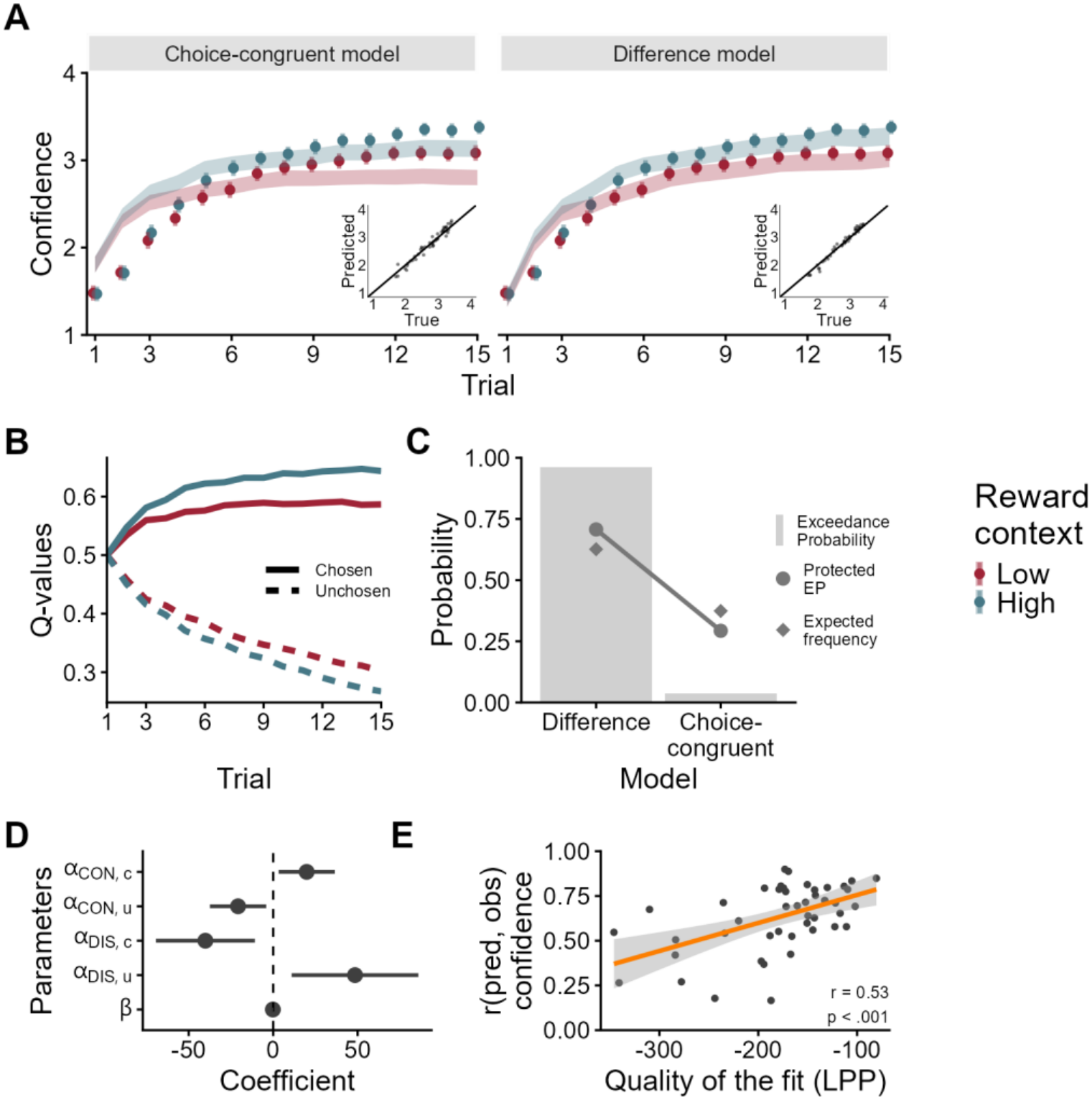
The overall strength effect does not imply choice-congruent computation of confidence: **(A)** Model predictions (shaded areas) show that both the choice-congruent model and the difference model can capture the effect of reward context on confidence. Insets show that the average predictions of both models closely match the empirical data. **(B)** Q-values for the chosen (solid lines) and unchosen (dashed lines) options as a function of trial number and reward context. Crucially, the Q-values for the unchosen option are reversed across contexts relative to the true generative means, being lower in the high-reward context. **(C)** Bayesian model comparison slightly favored the difference model over the choice-congruent model. **(D)** Regression parameters of the winning confidence model by the best-fitting parameters of the bandit choice. The four learning rates, but not the inverse temperature, significantly predicted the winning confidence model. Positive values indicate that higher learning rates are associated with a greater likelihood of the choice-congruent model being selected as the winning model. The error bars represent the 95% confidence intervals. **(E)** The quality of the confidence fit, assessed by the correlation between predicted and observed confidence, is positively associated with the quality of bandit choice model performance. It is consistent with the assumption that confidence relies on the Q-values. Each dot represents an individual participant, the orange line indicates the linear regression fit, and the shaded area represents the 95% confidence interval.

To understand why the difference model was able to capture the reward context effect, we inspected the latent Q-values underlying confidence computations (see Figure 3B). As expected, the Q-values for the chosen option were higher in the high reward context than in the low reward context, *b* = 0.04, *t*(45) = 13.39, *p* < .001, CI95%[0.03; 0.05]. More importantly, however, the Q-values for the unchosen option (which is typically the incorrect option) were *lower* in the high reward compared to low reward context, *b* = -0.02, *t*(45) = - 4.93, *p* < .001, CI95%[-0.03; -0.01]. This is reversed compared to the generative reward where the incorrect option has a higher average reward in the high versus low reward context. The reason for this discrepancy is that participants engage in counterfactual updating of the unchosen option: whenever they increase the value of the chosen option they also “push down” the value of the unchosen option (i.e. *α_u_* > 0). Given that the chosen option has a higher Q-value in the high-reward context, this creates a lower Q-value for the unchosen option in that same high-reward context. As a consequence, the difference between Q-values increases, and the difference model thus predicts higher confidence in the high reward context. As the incorrect option is sampled less, the misrepresentation is not corrected. Additional analyses revealed that the interaction effect between reward context and trial on confidence remains significant in both models when including single-trial simulated accuracy as a predictor (choice-congruent model: *b* = 0.004, *t*(27475.28) = 15.74, *p* < .001, CI95%[0.003; 0.004], difference model: *b* = 0.01, *t*(27425.71) = 12.91, *p* < .001, CI95%[0.005; 0.01]). As in empirical data, the effect of reward context on simulated confidence is thus not explained by differences in accuracy. Finally, both models were able to capture the average confidence, as indicated by the high correlations between model average and empirical average confidence (choice-congruent model: r = 0.98, difference model: r = 0.99).

Formal model comparison provided only marginal support for the difference model over the choice-congruent model (exceedance probability *xp* = 0.96, protected exceedance probability *pxp* = 0.71, expected frequencies for the difference model: 0.63) (Figure 3C). One reason why it might be difficult to dissociate both confidence models from each other is that the computation of confidence in these models depends directly on the estimated Q-values and the associated learning rates. Indeed, as shown in (Figure 3D), results from a logistic regression show that the four learning rates explain a large amount of variability in confidence model winning (Tjur’s *R*^2^=66%). This suggest that the latent Q values provide a strong constraint on our ability to unravel the computations underlying confidence.

Using the best-fitting confidence model to account for inter-individual differences, we found that the trial-level correlation between predicted and empirical confidence responses was moderate (*M* = 0.63, *SD* = 0.19). Interestingly, these assocations were stronger among participants whose choices were better explained by the reinforcement-learning model, as indicated by the LPP, *r*(44) = 0.53, *p* < .001, CI95%[0.28; 0.71] (Figure 3E). This suggests that participants whose data are better explained by Q-learning, their confidence judgments are also better explained by those same Q-values, in line with the assumption that confidence judgments are based on extracted Q-values. However, the quality of the reinforcement-learning fit did not significantly predict which confidence model provided the better account of participants’ confidence judgments, *b* = -0.01, *z* = - 1.9, *p* = .06, CI95%[-0.02; 0.00].

In sum, results from computational modeling suggest that in the context of a reinforcement learning task, the overall-strength effect does not necessarily reflect a biased computation of confidence. Even though the difference model seemed to provide a better fit to the data, both the difference model and the choice-congruent model were able to capture higher confidence in high-reward contexts.

#### Interim conclusion

Data of Experiment 1 show for the first time that the overall-strength effect can also be induced in a reinforcement learning task. Even when controlling for accuracy and reaction time, confidence was higher in a high reward context compared to a low reward context. Computational modeling of our findings revealed that this difference does not require a biased confidence computation. Indeed, a confidence model based on the difference between the value of the two options (i.e. difference model) was able to capture the effect of context on confidence and fitted the data the best. Follow-up analyses of our data indicate that the difference model can produce the overall strength effect due to a combination of two factors: counterfactual updating and undersampling. First, although participants correctly estimated the value of the correct option to be higher in the high reward context, due to counterfactual updating they also tended to estimate the value of the incorrect option to be *lower* in the high reward context. Second, because participants undersample the incorrect option this misrepresentation is not corrected which maintains this larger differences between the two options. Importantly, this interpretation of our findings makes a specific prediction: forcing participants to sufficiently sample both options should overcome the misrepresentation of the unchosen option. As a consequence, if confidence is computed following the difference model then the reward context effect on confidence should disappear. However, if confidence is computed following the choice-congruent rule, the reward context effect should be found regardless of whether participants have an accurate representation of the incorrect option.

## Experiment 2

### Methods

#### Statement of openness

The pre-registration of the second study can be found at https://doi.org/10.17605/OSF.IO/HR5K3. The pre-registration deviations are listed in the Table S2 in the additional document.

#### Participants

Seventy participants took part in return for course credit. In addition, it was indicated that the three participants with the highest sum of rewards were also gratified by a €10 voucher. As pre-registered, data were excluded from participants with chance level performance (N = 7) and no significant association between accuracy and confidence (N =1). Our final sample thus comprises 62 participants (52 women, 59 right-handed, *M*_age_ = 18.7, *SD*_age_ = 0.8; note that age was missing for two participants). Thirty-six participants reported in the debriefing that they noticed that half of the block had higher average reward for the two options. This study was approved by the local ethics committee of KU Leuven (SMEC G-2024-8470-R7(AMD)).

#### Procedure

Participants performed the same bandit task as in experiment 1 with the following changes. In half of the learning blocks participants were instructed by the computer which of the two options to select (i.e. forced-choice learning blocks). The selection of the trials was pseudo-random with the requirement that each option was sampled equally. The other half of the learning blocks (i.e. free-choice learning blocks) were similar to Experiment 1, except for the following differences. First, the confidence scale was changed to a continuous scale (0 [sure wrong] to 100 [sure right]) because on forced-choice trials participants were occasionally forced to select the worst option and thus could indicate high confidence in selecting the incorrect option. Second, participants rated their expected reward for a specific field on four occasions across the ten trials. Participants reported confidence using a circular rating scale and estimation using a linear rating scale (mapping counterbalanced between participants). However, about a third of the participants were unable to accurately provide such reports as their ratings were not different between the correct and the incorrect option (N = 21/62). This cast doubt on the quality of the estimation scale and whether the instructions were sufficiently clear. Therefore, data from the estimation scale were discarded from analysis (i.e. and those 21 participants were included in the main analyses). Analysis of the estimation data is reported in the Supplementary Materials Figure S15. Third, to maintain the experiment in a 1h timeframe, the number of trials within a learning block was reduced from 15 to 10 trials but the overall number of learning blocks was maintained at 40.

#### Modeling

Modeling methodology Section S4 and results Section S5 are reported in supplementary materials as they were not the main purpose of the study. Results were comparable to Experiment 1.

## Results

### Planned model-free analyses

First, we focused on the free-choice trials to test whether we could replicate the key findings from Experiment 1. Indeed, we found that while accuracy did not differ significantly between reward contexts, *b* = -0.01, *t*(61) = -0.56, *p* = .58, CI95%[-0.03; 0.01], confidence was higher in the high reward context compared to the low reward context, *b* = 1.91, *t*(61) = 4.07, *p* < .001, CI95%[0.97; 2.85] (see Figure 4A-B). The positive slope was present in 44 out of 62 participants. Similar to Experiment 1, the effect of reward context on confidence increased over trials, *b* = 0.42, *z* = 3.84, *p* < .001, CI95%[0.21; 0.63]. Cluster-based permutation analysis revealed a difference in confidence as a function of reward context between trials 4 to 8, as well as on trial 10. For accuracy, there was no interaction between reward context and trial, *b* = -0.003, *z* = -0.12, *p* = .90, CI95%[-0.04; 0.04], and no significant clusters were found (Figure 4C-D). As a sanity check, we again confirmed that the reward context effect on confidence remained significant after including accuracy as predictor in the model (main effect of reward context on confidence, *b* = 2.01, *t*(60) = 4.62, *p* < .001, CI95%[1.14; 2.88], and interaction effect between reward context and trial, *b* = 0.44, *z* = 4.39, *p* < .001, CI95%[0.24; 0.64]). We further ruled out a speed–accuracy trade-off as an explanation for the observed dissociation Section S3. Thus, similar to experiment 1, the effect of reward context on confidence cannot be explained by performance on the bandit task. In sum, we fully replicated the key finding from Experiment 1: an overall-strength effect in reinforcement learning.

**Figure 4:**
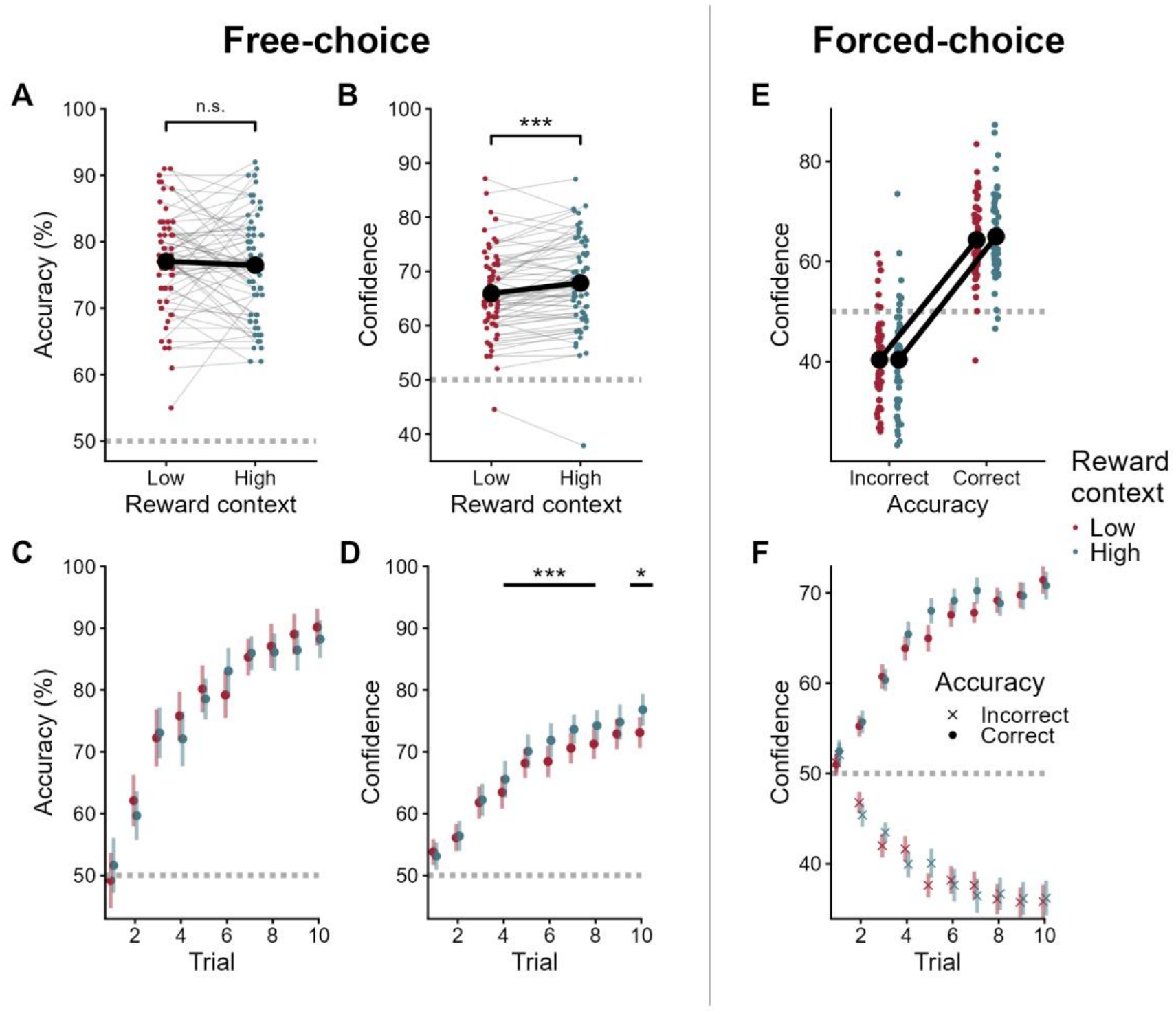
Confidence is affected by reward context only in free choice trials: Consistent with the findings from Experiment 1, on free-choice trials, **(A)** mean choice accuracy did not differ significantly between reward contexts, whereas **(B)** mean choice confidence was significantly higher in the high-reward context. Furthermore, **(C)** the effect of reward context on choice accuracy was not significantly modulated by trial number, whereas **(D)** the effect of reward context on choice confidence increased over the course of the learning block. In forced-choice trials, **(E)** mean choice confidence distinguishes between correct and incorrect choices but is not modulated by reward context. **(F)** Mean confidence for correct and incorrect choices across trials and reward contexts in forced-choice trials, showing no modulation of confidence by reward context. Each dot represents an individual participant in panels A–B-E, with black circles indicating the across-participant mean. In panels C-D-F, each dot represents the across-participant mean for a given trial and reward context (and accuracy in panel F). Error bars indicate standard errors. Gray dashed lines in panels A and C indicate chance-level performance, and a confidence at guessing level in panel B-D-E-F. Black lines indicate the onset of trial-wise clusters reaching statistical significance (C-D-F). Statistical significance is indicated by *p < .05, **p < .01, and ***p < .001.

Second, we focused on the forced-choice trials to address the central question of Experiment 2: does the reward-context effect disappear when participants are forced to sample both options equally, thereby allowing them to form a more precise representation of the unchosen option? Before addressing this question, we first established that their confidence tracks accuracy despite them not making the choices. Confidence was indeed significantly higher for correct than for incorrect forced-choices, *F*(1, 61) = 217.41, *p* < .001, 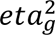 = .69. Crucially, and in line with our hypothesis, there was no significant main effect of reward context on confidence about forced-choices, *F*(1, 61) = 1.09, *p* = .30, 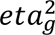 = .00, and this (absence of an) effect was not modulated by whether participants chose the correct or incorrect option (i.e. no interaction effect), *F*(1, 61) = 0.55, *p* = .46, 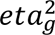 = .00 (Figure 4E).

We then added the temporal dimension and also did not find any significant influence of trial number, whether it is with the reward context, *b* = 0.01, *z* = 0.08, *p* = .94, CI95%[-0.28; 0.3] or its influence on the interaction between reward context and accuracy, *b* = 0.04, *z* = 0.19, *p* = .85, CI95%[-0.37; 0.45] (Figure 4F). Importantly, the significant main effect of reward context on confidence for the free choice-trials was significantly larger than the absence of such effect on forced choice trials (interaction analysis: *b* = 2.24, *t*(61) = 3.88, *p* < .001, CI95%[1.08; 3.39]).

In sum, while we replicated the dissociation between confidence and accuracy for free choice-trials, confidence was not significantly influenced by reward context when participants were forced to equally sample both options. These results are in line with our hypotheses that the overall-strength effect on confidence is not due to a biased computation of confidence, but instead due to a biased representation of the unchosen option.

### Flexible confidence computations best fit empirical data

**Figure 5:**
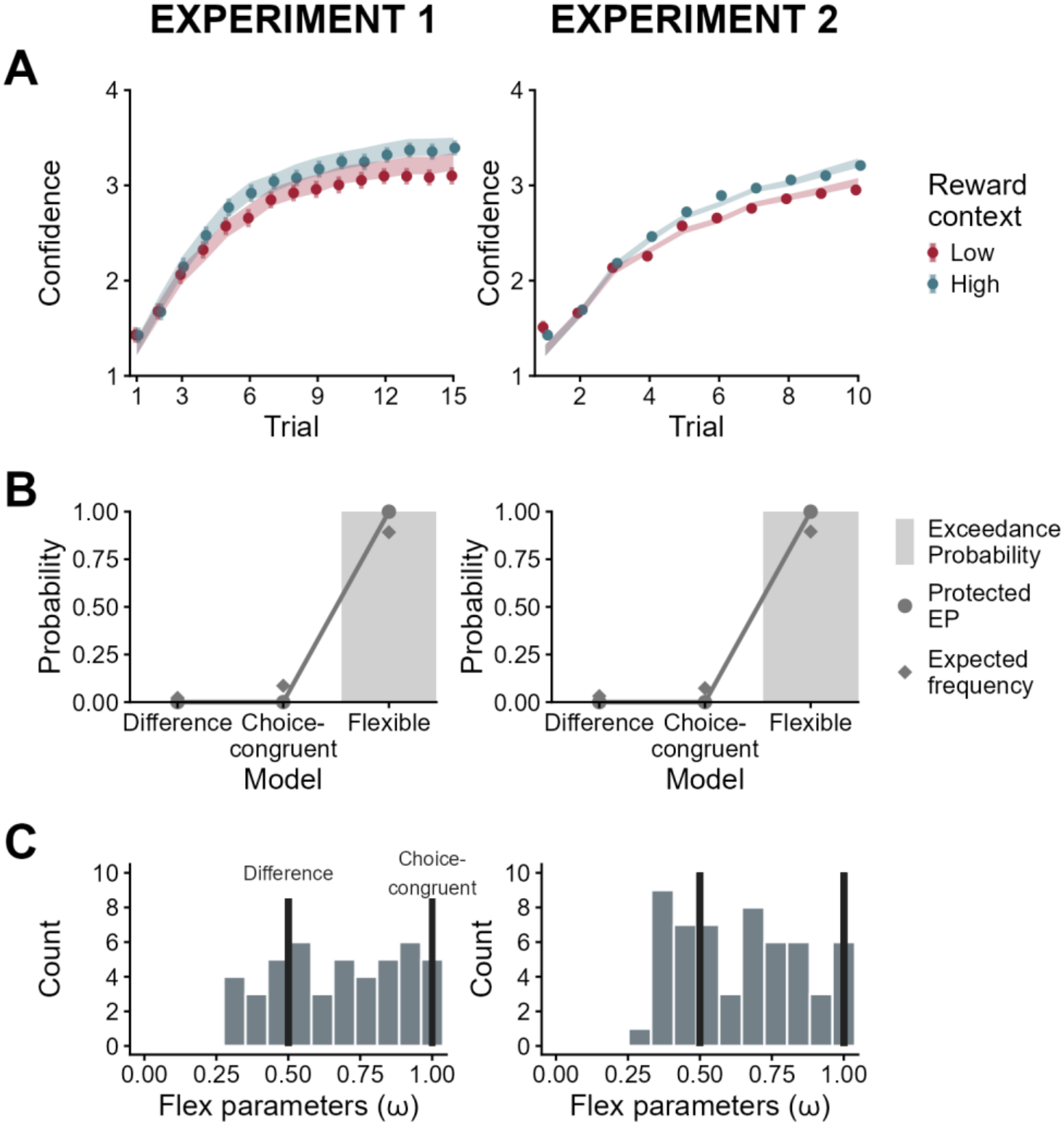
Flexible confidence computations provide the best fit to the empirical data. **(A)** Model predictions from the flexible model provide an excellent fit to the data, capturing both the reward-context effect as well as the increase of confidence over time. The shaded area represents the standard error of the model predictions, while dots and their corresponding error bars indicate the observed confidence values and their standard errors. **(B)** Bayesian model comparison provides strong evidence in favor of the flexible model over both the difference model and the choice-congruent model. **(C)** The distribution of the flexible model’s parameter *ω* indicates that participants tend to exhibit a partial bias in their confidence computations. The black vertical lines at 0.5 and 1 indicate the parameter values corresponding to the difference model and the choice-congruent model, respectively.

In both experiments, we found strong inter-individual variability in terms of which confidence model best fitted the empirical data (expected frequencies close to 0.5). One outstanding question is whether this reflects true variability, or whether instead participants compute confidence using a strategy that falls in between these two extreme model variants. We therefore explored a third model that incorporates both Q-values into the computation of confidence, but now allow for differential weighting of the chosen and unchosen options: *ω* ⋅ *Q_t_*(*c*) − (1 − *ω*) ⋅ *Q_t_*(*u*). When *ω* = 1, this model is equivalent to the choice-congruent model. When *ω* = 0.5, it is equivalent to the difference model.

In addition, visual inspection of the model fits (see Figure 3A and Figure S24A) revealed that both the difference and the choice-congruent model overestimated confidence during the first trials and underestimated confidence during the final trials of a learning block. One possible explanation for this mismatch is that confidence judgments incorporate additional information related to learning, notably the time in the learning block. To explore this possibility, we additionally included trial number in the confidence computation. Because time is expected to have a negative effect at the beginning and eventually plateau once participants have learned the option values, we used the log-transformed, centered trial number as a predictor 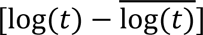 where *t* is the trial number. A free parameter (*τ*), ranging from 0 to 0.2, controlled the contribution of this time-related component to confidence judgments.

The resulting model included five free parameters for the computation of confidence: the relative weighting parameter (*ω*), the information contribution parameter (*τ*), and three thresholds defining the mapping from the latent confidence variable to discrete confidence ratings. The latent confidence variable was defined as follows:

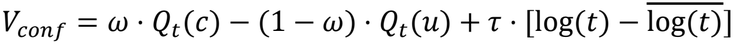

This flexible model strongly outperformed the two previously considered confidence models in both Experiment 1 (Δ BIC with the best model = -110.72, *pxp* = 1) and Experiment 2 (Δ BIC = -17.94, *pxp* = 1). Inspection of the key parameters of this model revealed that the relative weighting parameter (*ω*) was *M* = 0.67 (*SD* = 0.21) in Experiment 1 and *M*=0.64 (*SD* = 0.21) in Experiment 2, significantly greater than 0.5 in both experiments (Experiment 1: *b* = 0.17, *t*(45) = 5.52, *p* < .001, CI95%[0.11; 0.24]; Experiment 2: *b* = 0.14, *t*(55) = 4.81, *p* < .001, CI95%[0.08; 0.2]) and smaller than 1 (Experiment 1: *b* = -0.33, *t*(45) = -10.31, *p* < .001, CI95%[-0.39; -0.26]; Experiment 2: *b* = -0.36, *t*(55) = -12.6, *p* < .001, CI95%[-0.42; -0.3]), showing that participants placed more weight on the chosen option than the unchosen option when forming confidence judgments. The average of the time-component *τ* was *M* = 0.1 (*SD* = 0.06) in Experiment 1 and *M*=0.08 (*SD* = 0.06) in Experiment 2, significantly superior to 0 in both experiments (Experiment 1: *b* = 0.1, *t*(45) = 11.45, *p* < .001, CI95%[0.08; 0.11]; Experiment 2: *b* = 0.08, *t*(55) = 10, *p* < .001, CI95%[0.06; 0.09]). This suggests that participants’ confidence judgments were also influenced by the time in a learning block.

## Discussion

Accurately computing confidence is crucial in order to flexibly adapt to the environment. However, various studies have reported dissociations between confidence and accuracy. Understanding these deviations offers a window into the mechanisms underlying confidence formation. In the current work, we provide evidence from two-preregistered studies that one of those dissociations typically studied in perceptual tasks, the overall-strength effect, generalizes to reinforcement learning. In a two-armed bandit task, subtly increasing the average reward for both choice options, while keeping their relative difference similar, selectively increased confidence. Importantly, while superficially such dissociation might be interpreted as some form of confidence bias, we show that this effect does not necessarily reflect a biased computation of confidence. Instead, our results show that the overall-strength effect in reinforcement learning is caused by a biased representation of the incorrect option. Finally, we found that confidence formation is best captured by a model that integrates estimated values from both options, but with a greater weight on the chosen option.

### Generalization of the overall-strength effect

Across two separate experiments, using different samples and different confidence scales, our novel manipulation revealed an effect analogous to the overall-strength effect in perceptual decision making, but now in the context of reinforcement learning. Participants reported consistently higher confidence in a high-reward context compared to a low-reward context, even after accounting for any difference in reaction time or accuracy. More than just offering another way of dissociating confidence from accuracy (for a similar dissociation, Ting et al., 2020), our findings suggest that the overall-strength effect might be a general phenomenon that can be observed across different cognitive domains, not just perceptual decision-making (Rahnev, 2026). Such behavioral generalization has important implications for the ongoing debate regarding the domain-generality of confidence. Specifically, the literature seems to converge towards the existence of both domain general (Rouault et al., 2023) and domain-specific mechanisms (Morales et al., 2018) underlying confidence judgments. The behavior generalization that we found provides evidence that the same types of biases appear across domains. Future work could strengthen this claim by testing whether the magnitude of these biases correlates between domains, as well as investigating whether the overall strength effect can also be find in even other domains, such as confidence about memory (Mazancieux et al., 2023) or about reasoning (Ackerman & Thompson, 2017).

### The overall-strength effect does not require choice-congruent computation

Our computational modeling revealed that both the difference model and the choice-congruent model were able to capture the effect of reward context on confidence. Particularly for the difference model, this has important implications as it shows that even an unbiased computation of confidence can produce dissociations between confidence and accuracy. This finding contradicts with previous literature that interprets the overall-strength effect in perception as a direct behavioural consequence of a biased confidence computations that relies on the evidence of the chosen option (Koizumi et al., 2015; Zylberberg et al., 2012). In the current work, both the modeling of experiment 1 and the behavioral results of Experiment 2 converge where the overall strength effect occurs due to a biased representation of the incorrect option. Similarly Khalvati et al. (2021) found that the apparent overweighting of the chosen option between confidence and accuracy in perceptual task arises from the incomplete knowledge of the environment of the observer, in line with our claim that *incorrect* knowledge of the environment drives the behavioral effect.

Thus, a key implication of our findings is that a behavioral dissociation that might, at first glance, be interpreted as evidence of biased confidence computations can arise even when confidence computations are unbiased. As noted by Rahnev (2026), this distinction is not always clearly maintained in the literature. Specifically, the observed behavioral dissociation is sometimes referred to as positive evidence bias, although this term has also been used to describe the underlying computational mechanism (i.e., the choice-congruent model) (Samaha & Denison, 2022; Shekhar & Rahnev, 2024). Our findings underscore the importance of distinguishing between these two levels of explanation: the behavioral phenomenon itself and the computational mechanism that gives rise to it.

### Small but consistent bias in confidence computation

When only comparing the fully biased model (in which confidence was computed solely from the value of the chosen option) to the fully unbiased model (in which confidence was computed from value difference), we found strong inter-individual variability in model fit. One possible explanation for this variability is that these two models are the extremes of a continuum, and participants might instead be slightly biased (instead of all-or-none). Following the work of Shekhar & Rahnev (2024) on perception, we thus fitted a model with asymmetric weighting of the values of both options, and we additionally included a time component. This model clearly outperformed the other two competing models. The *ω* parameter that captures the flexible weighting was significantly above 0.5 (i.e. reflecting the fully unbiased computation scenario) and significantly lower than 1 (i.e. reflecting the fully biased computation scenario). This shows that participants assign greater weight to the chosen option while nevertheless retaining information about the unchosen option. This interpretation is consistent with modeling work from Salem-Garcia et al. (2023), who reported that both the difference in Q-values and the value of the chosen option significantly predicted confidence. Additionally, Sun et al. (2025) reported a similar differential weighting for the chosen and unchosen option in a value-based decision making task. Together, our results support an account in which confidence reflects an asymmetric integration of information from both available options, rather than relying exclusively on the chosen option or on a direct comparison between alternatives.

As to why participants exhibit a slight bias in confidence computation, we remain agnostic. One possible explanation is that this bias reflects a suboptimal weighting of the information available to participants (Zylberberg et al., 2012). As proposed by Salem-Garcia et al. (2023), selecting an option may increase attention to that option, thereby increasing the weight assigned to its associated value when computing confidence. This interpretation is consistent with findings showing that attended information receives greater weight during decision-making (Krajbich & Rangel, 2011). We propose that a similar attentional weighting mechanism may also operate during confidence computation. However, this apparent bias may reflect an optimal strategy under a more realistic model of the world, for example, when the number of relevant dimensions is high (Luczak et al., 2026; Maniscalco et al., 2016). Although our task involved only two options, it is possible that participants relied on a more general computational strategy that extends beyond the specific demands of our task.

## Conclusion

Taken together, our findings show that the overall-strength effect extends beyond perceptual decision-making to reinforcement learning. Across two pre-registered experiments, confidence was consistently higher in a high-reward context while accounting for any differences in task performance. The computational analyses indicate that this behavioural effect cannot by itself distinguish between a choice-congruent and a difference model, as both models predict higher confidence in the high-reward context. These findings demonstrate that confidence reports are sensitive to the overall reward context, but this effect does not imply a biased confidence computation but rather a biased representation of the environment. More generally, they highlight the importance of studying confidence across cognitive domains and of developing computational models that explicitly characterize the information used to form confidence.

## Supporting information

Preregistration deviations

## Appendices

### Simulation

The simulation associated to our experimental task used two different learning models. The first models corresponds to a Rescorla-Wagner model with a single learning rate that update the chosen option:

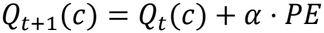

where *Q_t_*(*c*) describes the participants estimates of the chosen option *c* at time *t*, *PE* the prediction error equals to *r_t_* − *Q_t_*(*c*), and *α* being the learning rate. The second model includes a counterfactual updating model in which one learning rate updated the chosen option and the unchosen option:

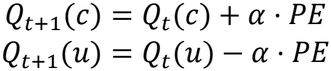

where *u* stands for the unchosen option. Compared to our four learning rates model used in this experiment, these two models allow us to simulate across a large amount of decision noises and learning rates without suffering for too high dimensionality. We crossed these two models with the two confidence computations, namely the difference model (confidence = *Q_c_* − *Q_u_*) and the choice-congruent model (confidence = *Q_c_*).

The number of blocks (40) and trials (15 per block) were set according to the empirical experiment. Half of the blocks were in the low-reward context (40-60) and the other half in the high-reward context (46-66). Initial Q-value were fixed at 50. We generated 30 learning rates between 0.1 and 1, crossed with 30 values for the inverse temperature on a linear space from 5 to 40. We excluded simulation with combination of parameters leading to a performance below 0.6.

**Figure S1:**
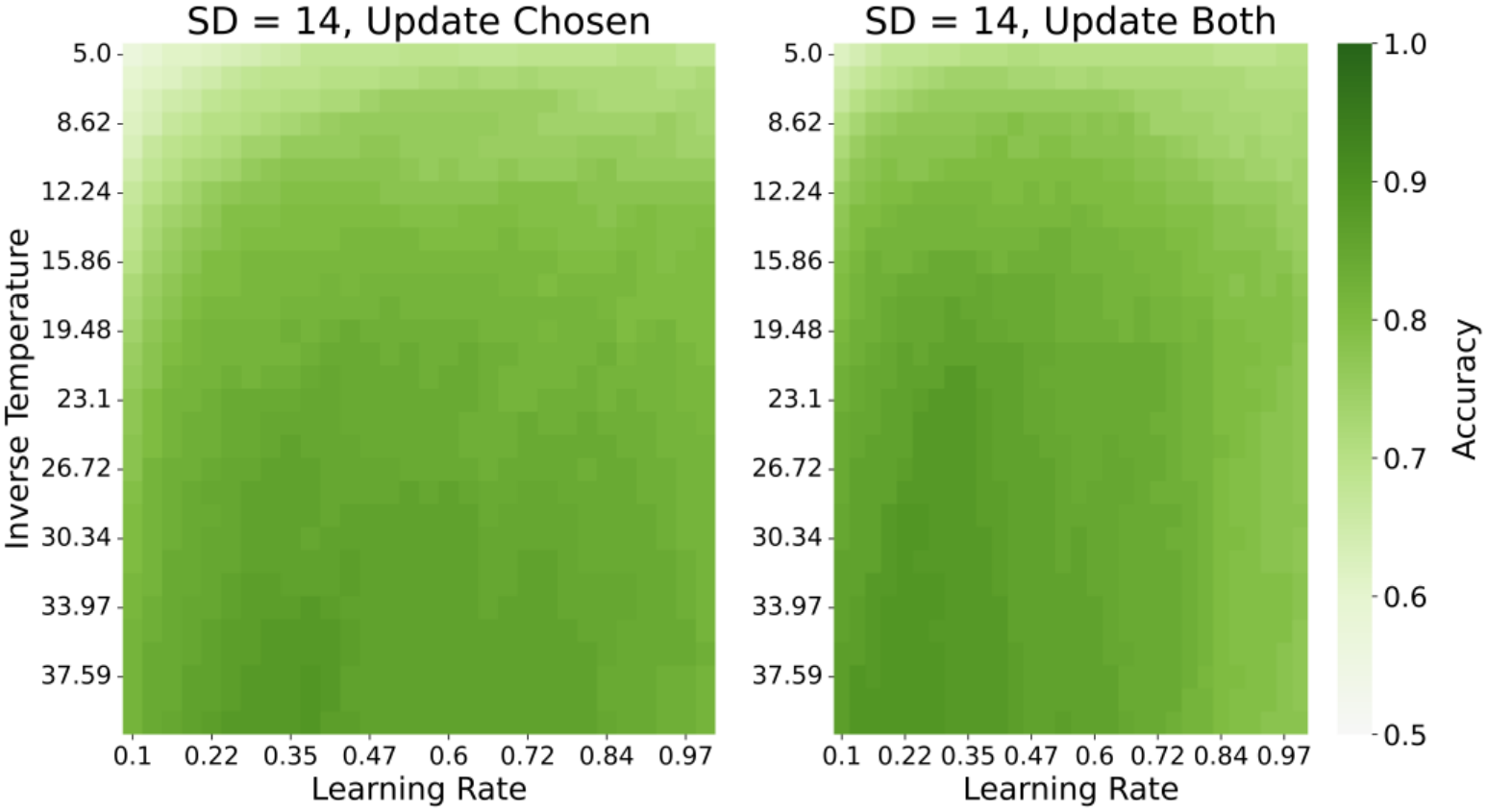
The plot displays the accuracy for the two learning models (Rescorla-Wagner and counterfactual updating) across different values of learning rates and inverse temperature. It shows that the parameter we choose are sensible as it leads to a high level of accuracy. The accuracy is computed as the proportion of correct choices across all trials. The color represents the accuracy, with greener colors indicating higher accuracy. The x-axis represents the learning rate, while the y-axis represents the inverse temperature.

**Figure S2:**
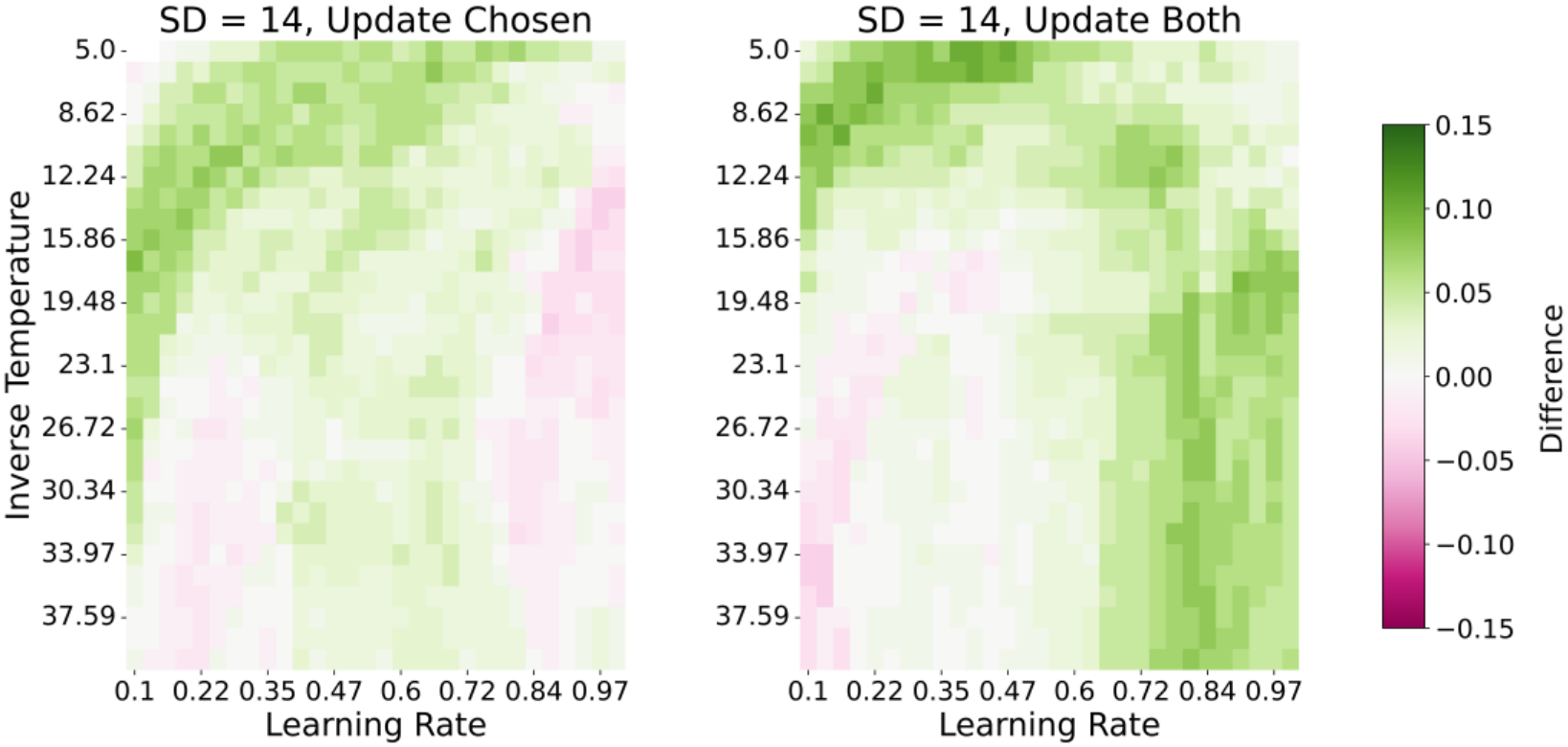
Higher accuracy is found across a wide range of parameters. The plot displays the difference in accuracy between the high-reward and low-reward contexts for the two learning models (Rescorla-Wagner and counterfactual updating) across different values of learning rates and inverse temperature. The color represents the difference in accuracy, with greener colors indicating higher accuracy in the high-reward context compared to the low-reward context. The x-axis represents the learning rate, while the y-axis represents the inverse temperature.

**Figure S3:**
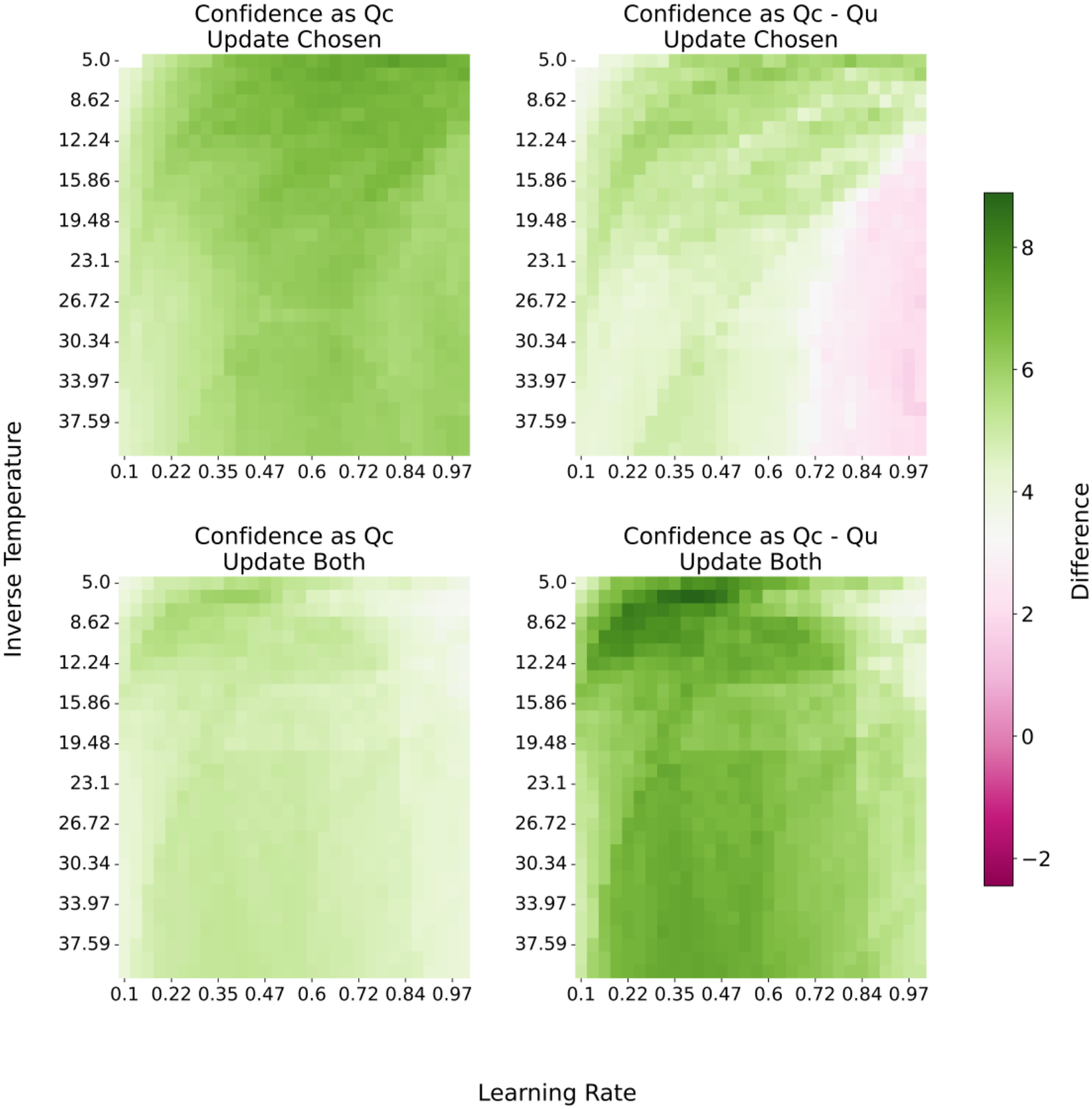
Higher confidence is found across a wide range of parameters. The plot displays the difference in confidence between the high-reward and low-reward contexts for the two learning models (Rescorla-Wagner and counterfactual updating) crossed with the two confidence computations (difference model and choice-congruent model), across different values of learning rates and inverse temperature. The color represents the difference in confidence, with greener colors indicating higher confidence in the high-reward context compared to the low-reward context. The x-axis represents the learning rate, while the y-axis represents the inverse temperature.

## Experiment 1

### Recovery

#### RL - Model recovery

After fitting both models to the empirical data, we generated synthetic datasets using the parameter estimates obtained for each model. Each synthetic dataset was then fitted with both candidate models to assess the extent to which the model used to generate the data could be recovered. Ideally, perfect model recovery would be achieved if the model used to generate each synthetic dataset was also identified as the best-fitting model. To quantify model recovery, we calculated the proportion of participants for whom each model yielded the highest LAME. In addition, we performed a Bayesian model comparison to estimate the posterior probability of each candidate model being the best model given the generated data.

**Figure S4:**
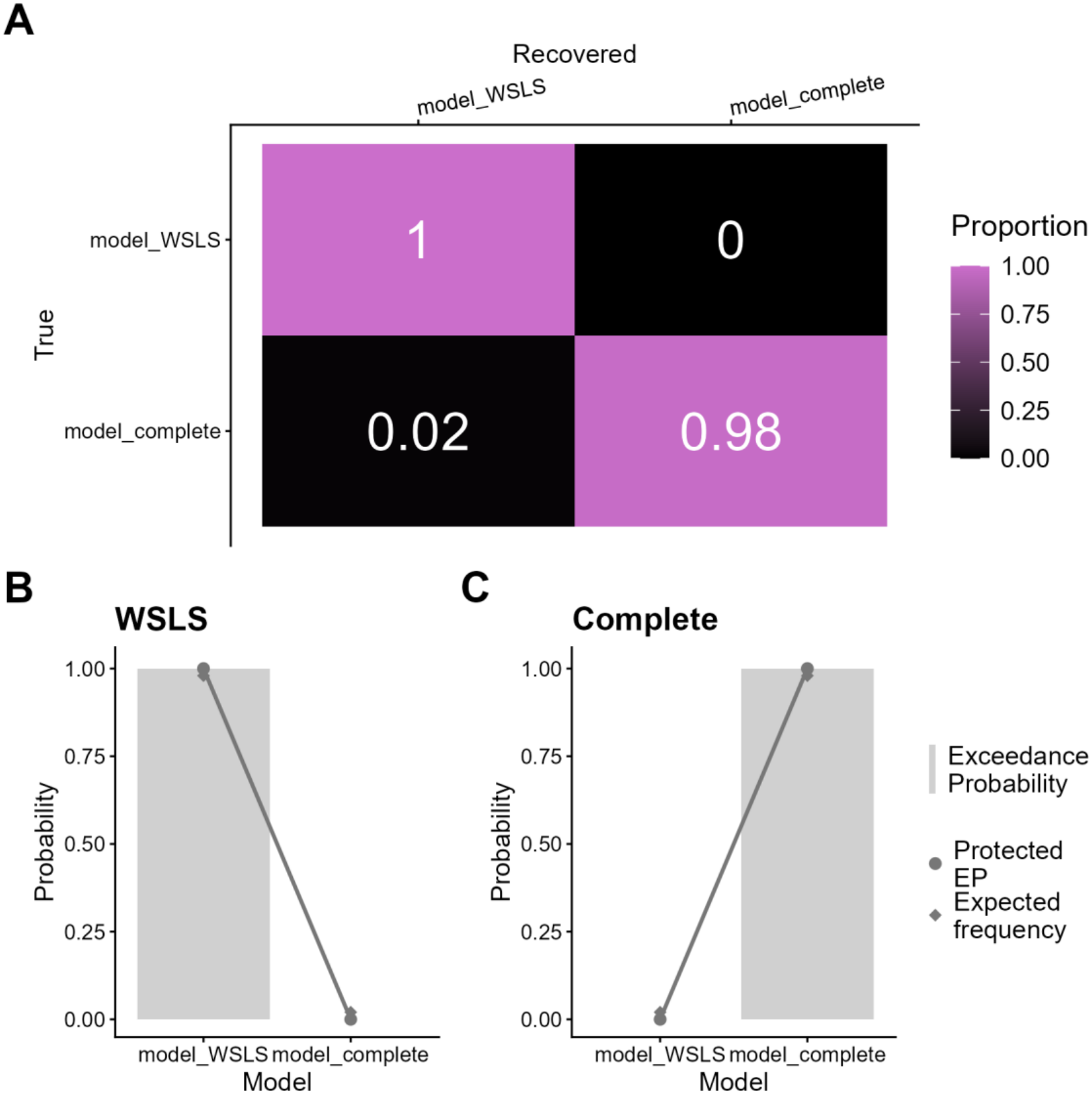
**(A)** The confusion matrix displays very good model recovery for the modeling of the two-armed bandit task between the reinforcement learning model and the Win-Stay-Lose-Shift model. The y-axis represents the model used to generate the data. The x-axis represents the model used to fit the data. The color represents the proportion of participants for which a given model was selected. **(B)** The plot displays the Bayesian model comparison when the data are generated according to the Win-Stay-Lose-Shift model (left) and the reinforcement learning model (right).

#### RL - Parameter recovery

To assess parameter identifiability, we generated synthetic datasets using the parameter estimates obtained from fitting the model to the empirical data. Simulating data based on participants’ individual parameter estimates preserves the empirical distributions of parameter values, as well as potential correlations between parameters, which may influence parameter recovery. Each synthetic dataset was then refitted using the same model to obtain parameter estimates. Ideally, perfect parameter recovery would be achieved if the parameters estimated from the synthetic data matched exactly the true parameter values used to generate the data. To quantify parameter recovery, we calculated the linear correlations between the estimated and generating parameter values across participants.

**Figure S5:**
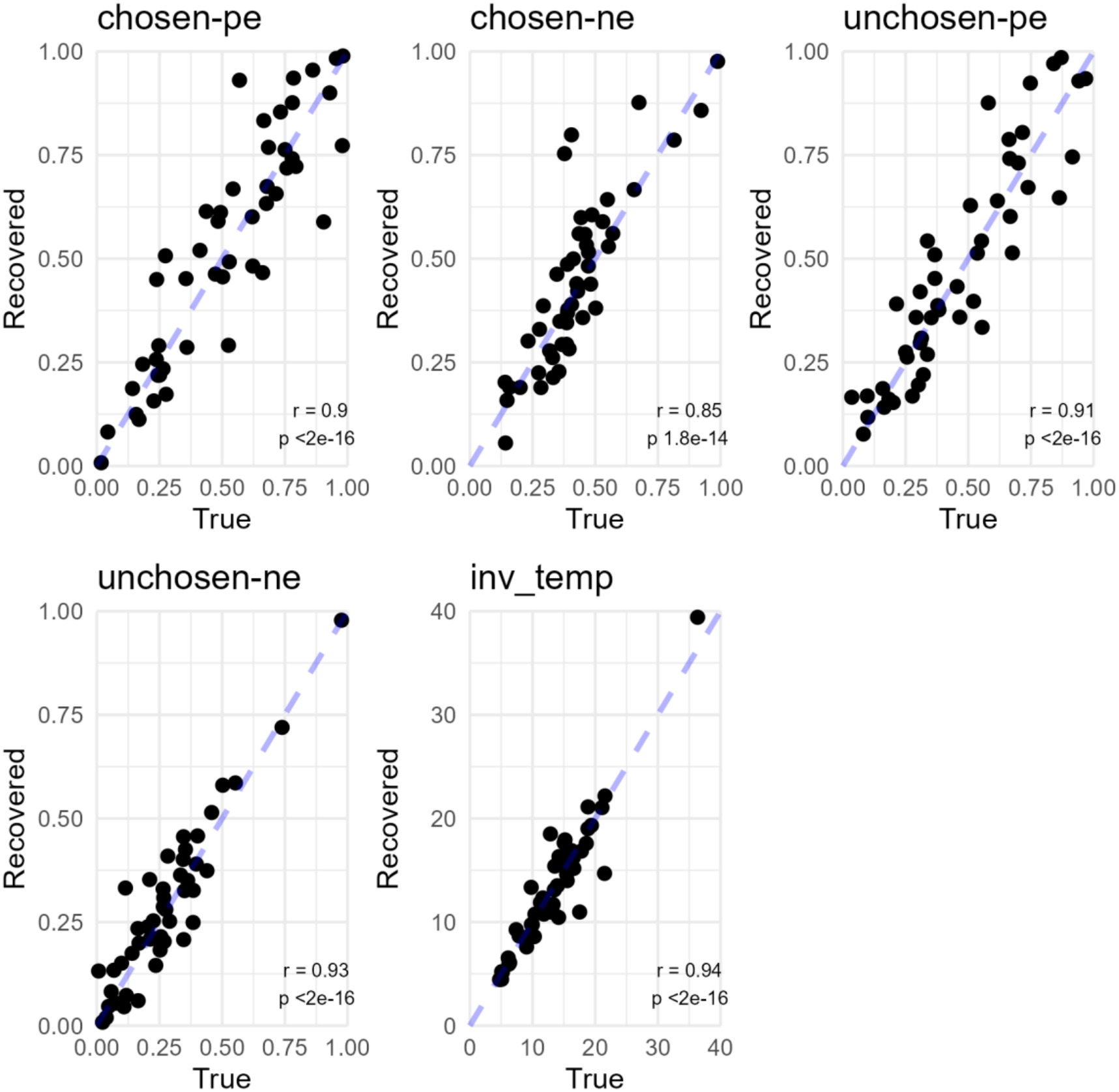
Parameter recovery for the reinforcement learning model. The plots illustrate the relationship between the true and recovered parameter values for each parameter: chosen-pe (*α_CON_*_,*c*_), chosen-ne (*α_DIS_*_,*c*_), unchosen-pe (*α_CON_*_,*u*_), unchosen-ne (*α_DIS_*_,*u*_) and the inverse temperature. Each point represents an individual observation, and the dashed lines indicate perfect parameter recovery. Parameters show strong positive correlations between their true and recovered values, indicating very good parameter recovery.

**Figure S6:**
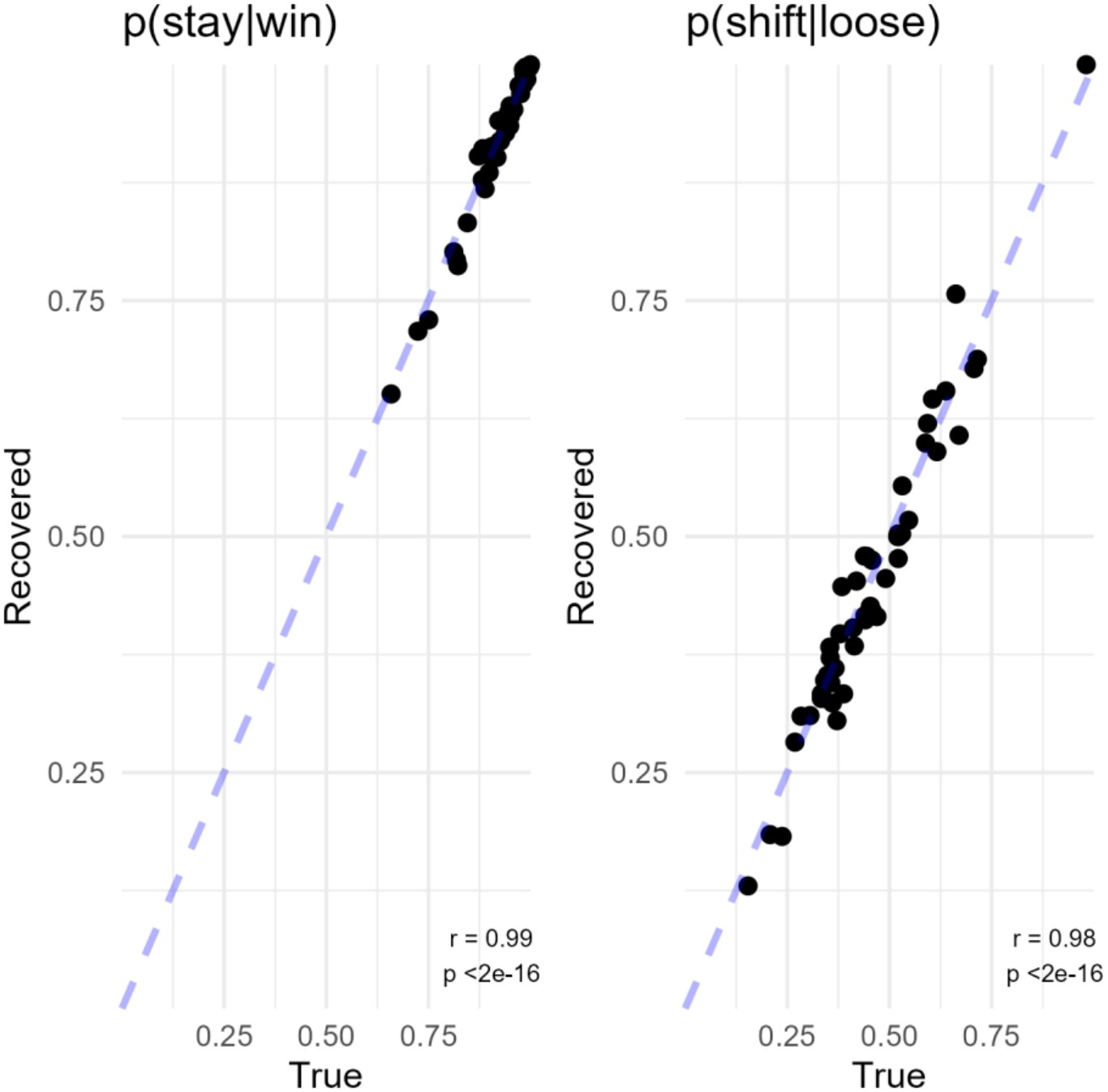
Parameter recovery for the WSLS model. The plots illustrate the relationship between the true and recovered parameter values for each parameter: (*p*(stay ∣ win)) (left panel) and (*p*(shift ∣ loose)) (right panel). Each point represents an individual observation, and the dashed lines indicate perfect parameter recovery. Both parameters show strong positive correlations between their true and recovered values, indicating excellent parameter recovery.

### Confidence - Model Recovery

**Figure S7:**
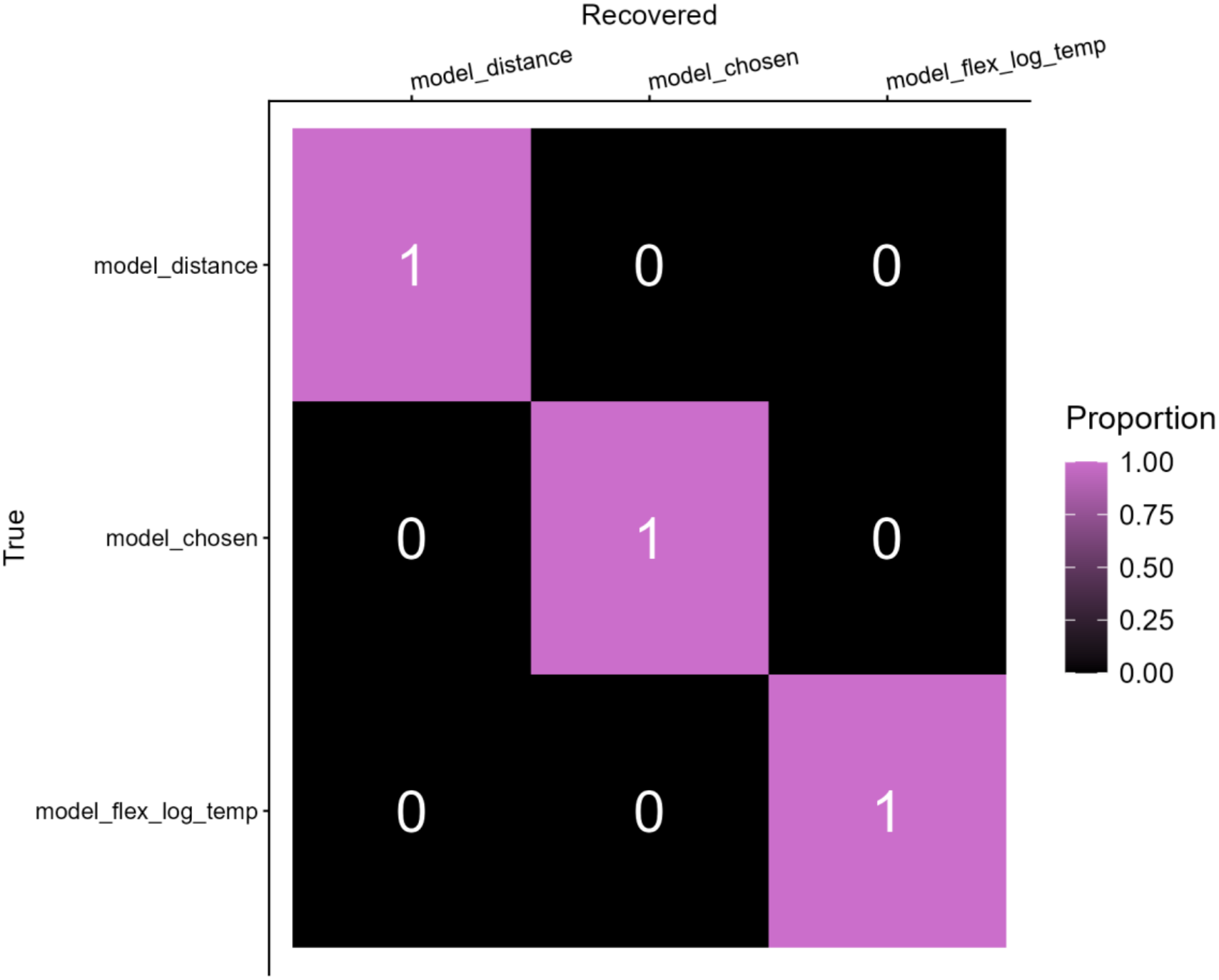
Confusion matrix for the confidence modeling. The y-axis represents the model used to generate the data, while the x-axis represents the model used to fit the data. The color represents the proportion of participants for which a given model was selected.

#### Section S1: Confidence - Parameter recovery

For each confidence variable, we discretized the continuous values by the confidence thresholds obtained from the fitted models. We then fitted new confidence thresholds by minimizing the sum of squared differences between the predicted and synthetic confidence ratings for the confidence variable. We correlated the thresholds used to generate the confidence prediction with the obtained thresholds.

**Figure S8:**
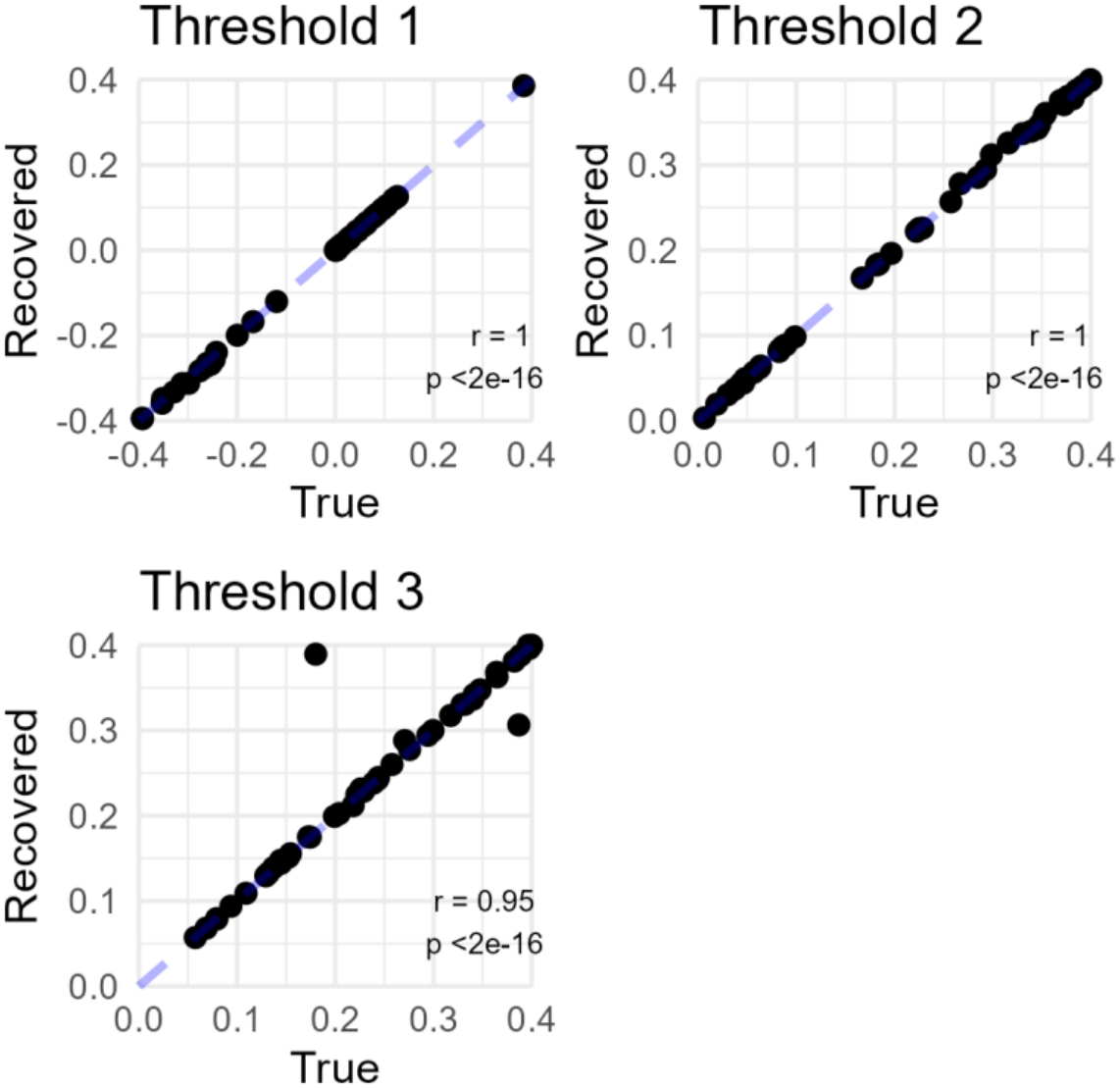
Parameter recovery for the difference model. The plots illustrate the relationship between the true and recovered parameter values for each thresholds used to discretize the continuous confidence variable. Each point represents an individual observation, and the dashed lines indicate perfect parameter recovery. Parameters show strong positive correlations between their true and recovered values, indicating excellent parameter recovery.

**Figure S9:**
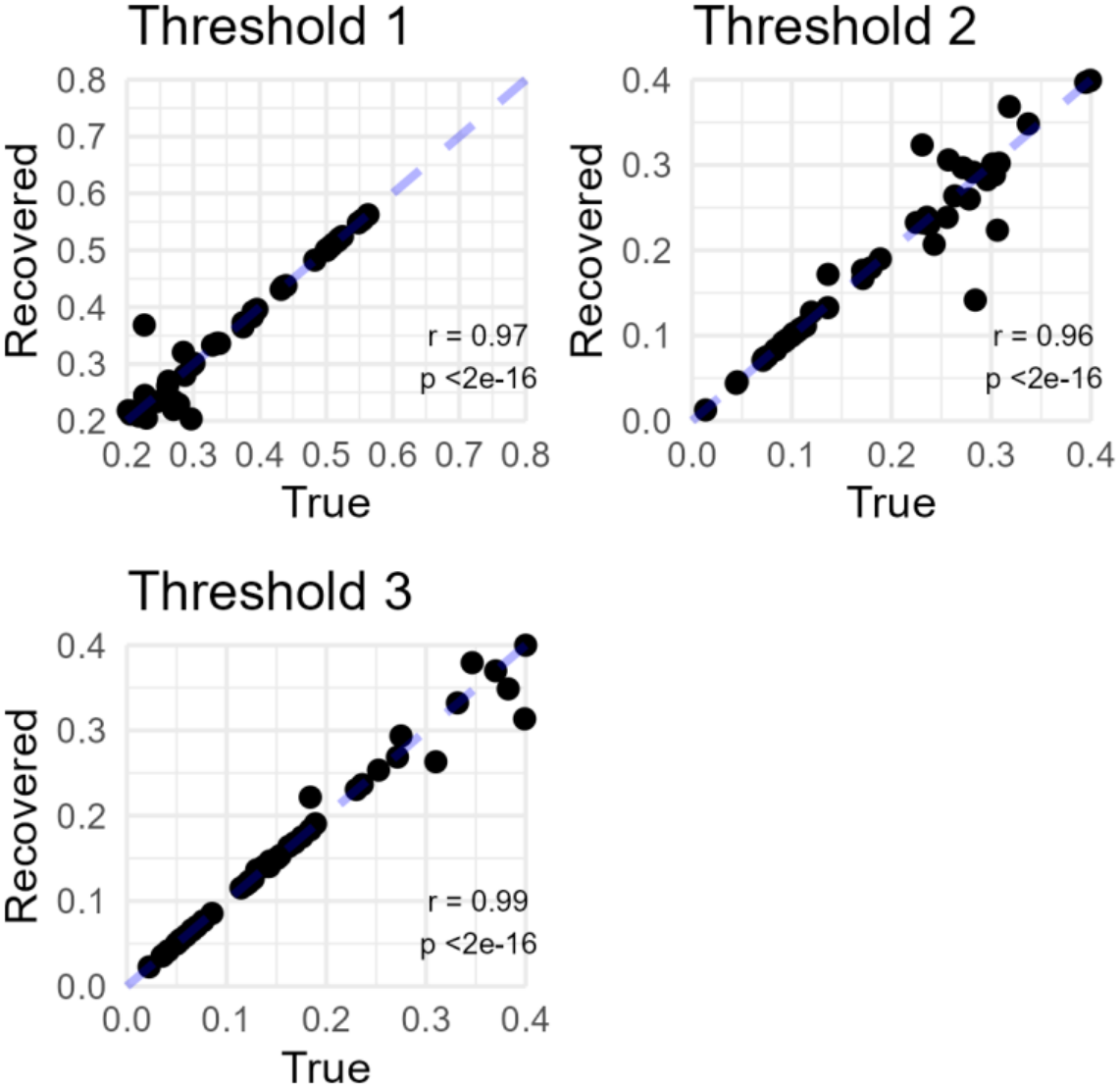
Parameter recovery for the choice-congruent model. The plots illustrate the relationship between the true and recovered parameter values for each thresholds used to discretize the continuous confidence variable. Each point represents an individual observation, and the dashed lines indicate perfect parameter recovery. Parameters show strong positive correlations between their true and recovered values, indicating excellent parameter recovery.

**Figure S10:**
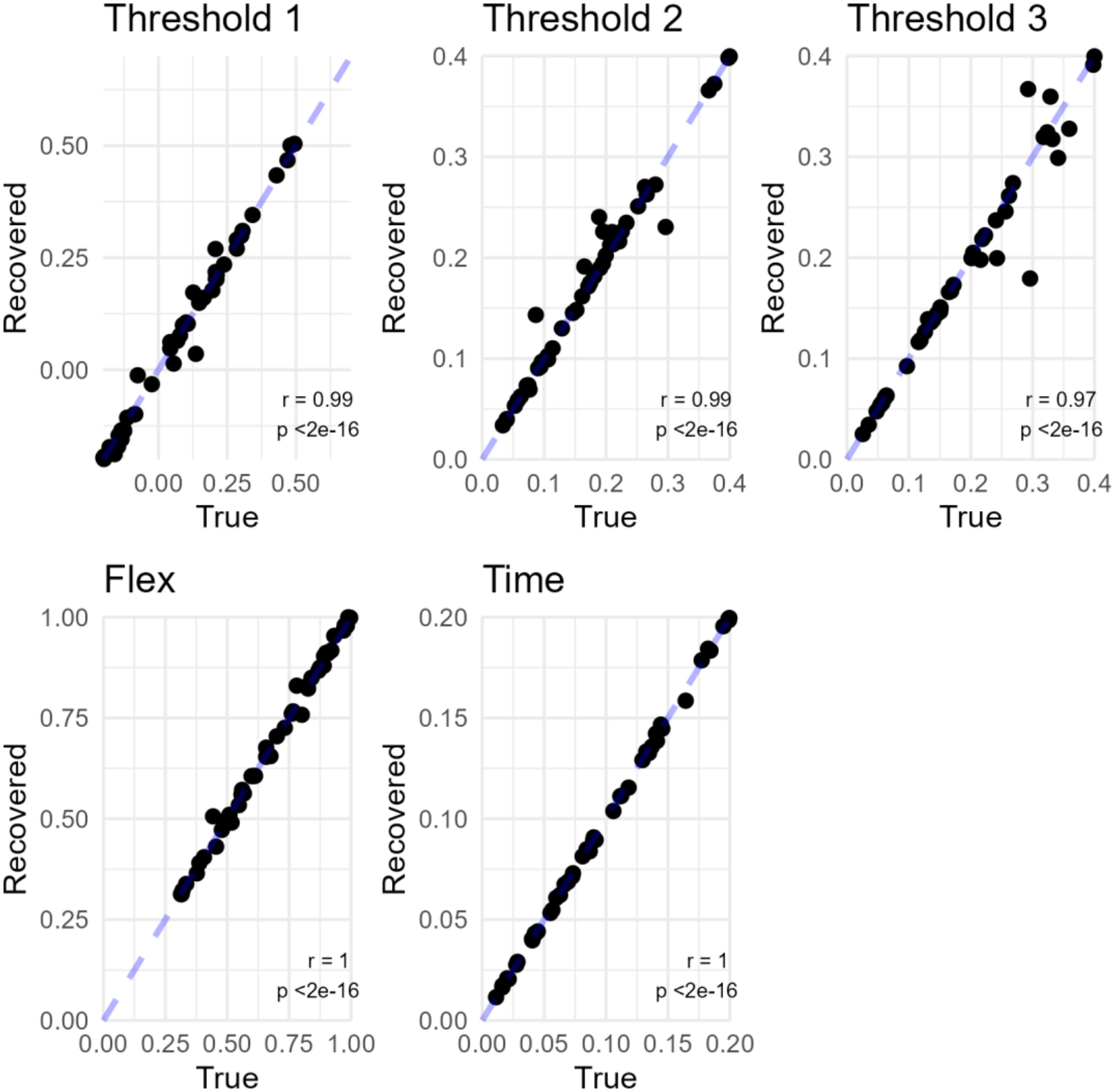
Parameter recovery for the flexible model. The plots illustrate the relationship between the true and recovered parameter values for each thresholds and additional parameters used to discretize the continuous confidence variable. Each point represents an individual observation, and the dashed lines indicate perfect parameter recovery. Parameters show strong positive correlations between their true and recovered values, indicating excellent parameter recovery. The flex parameters corresponds to the differential weight *ω*. The time parameter *τ* corresponds to the multiplier applied to the log-centered trial number.

#### Cluster-based permutation analysis

To assess the significance of the clusters while controlling the family-wise Type I error rate, we conducted a permutation analysis in which the reward-context labels were randomly shuffled within trials. For each permutation, we calculated the cluster statistic as the sum of the t-values within each cluster and retained the cluster with the largest absolute summed t-value. When no significant cluster was identified, the permutation statistic was set to zero. Repeating this procedure 10.000 times yielded the null distribution of the maximum cluster statistic expected under the hypothesis that reward-context labels were randomly assigned. The observed maximum cluster statistic was then compared with this null distribution to determine its statistical significance.

#### Section S2 - Response-times analysis

**Figure S11:**
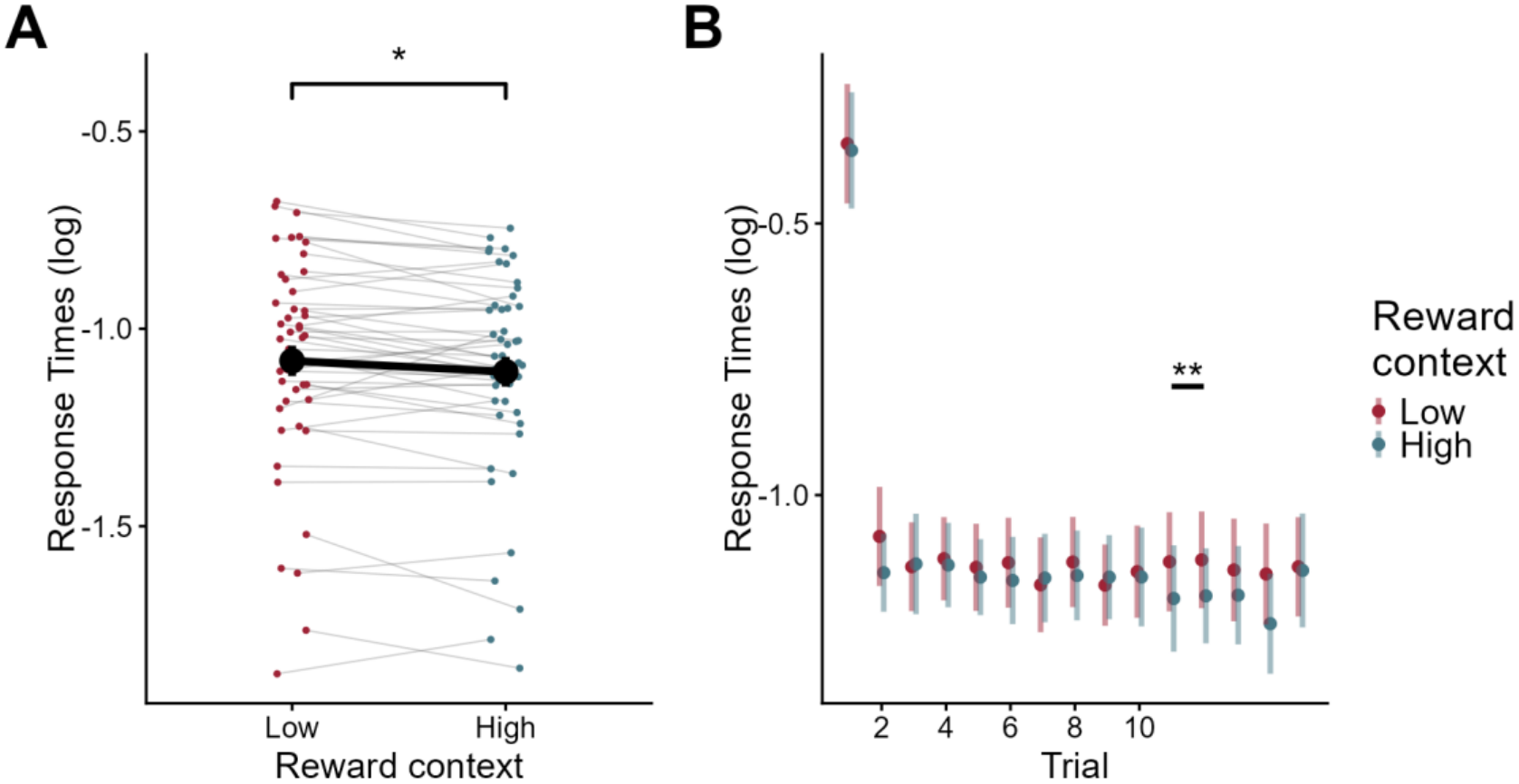
Response times are affected by the context. **(A)** Response times are faster in the high-reward context compared to the low-reward context. **(B)** Response times does not interact with trial number but show a small cluster of significant difference. In **(A)**, the dots represent the average response time for each participant in a specific context, while the black dots and corresponding line represent the average response time. Each dots in **(B)** represent the average response time for a specific trial and context. The black line in **(B)** represents the significant cluster identified by the cluster-based permutation analysis. All error bars represent the standard error.

To rule out the possibility that the dissociation was driven by a speed-accuracy trade-off or an influence of the response time, we repeated the same analyses investigating response time. After selecting trials below 3000 ms (trials discarded: 0.55%), and log-transformed it to improve model quality, we found faster responses in the high-reward context compared with the low-reward context *b* = -0.03, *t*(47) = -2.58, *p* = .01, CI95%[-0.05; -0.01]. However, we found no interaction effect between context and trial *b* = -0.003, *t*(28542.86) = -1.42, *p* = .16, CI95%[-0.01; 0.001]. A small cluster, from trial 11 to 12 was found. Finally, we tested whether the context effect on confidence remained after controlling for response times, trial effect and accuracy, *b* = 0.2, *z* = 8.33, *p* < .001, CI95%[0.16; 0.25]. The context effect on confidence is thus independent of both response times and accuracy. Note that response times was a significant predictor of confidence while controlling for trial effect, accuracy and context, *b* = -0.12, *z* = -4.9, *p* < .001, CI95%[-0.17; -0.07].

**Figure S12:**
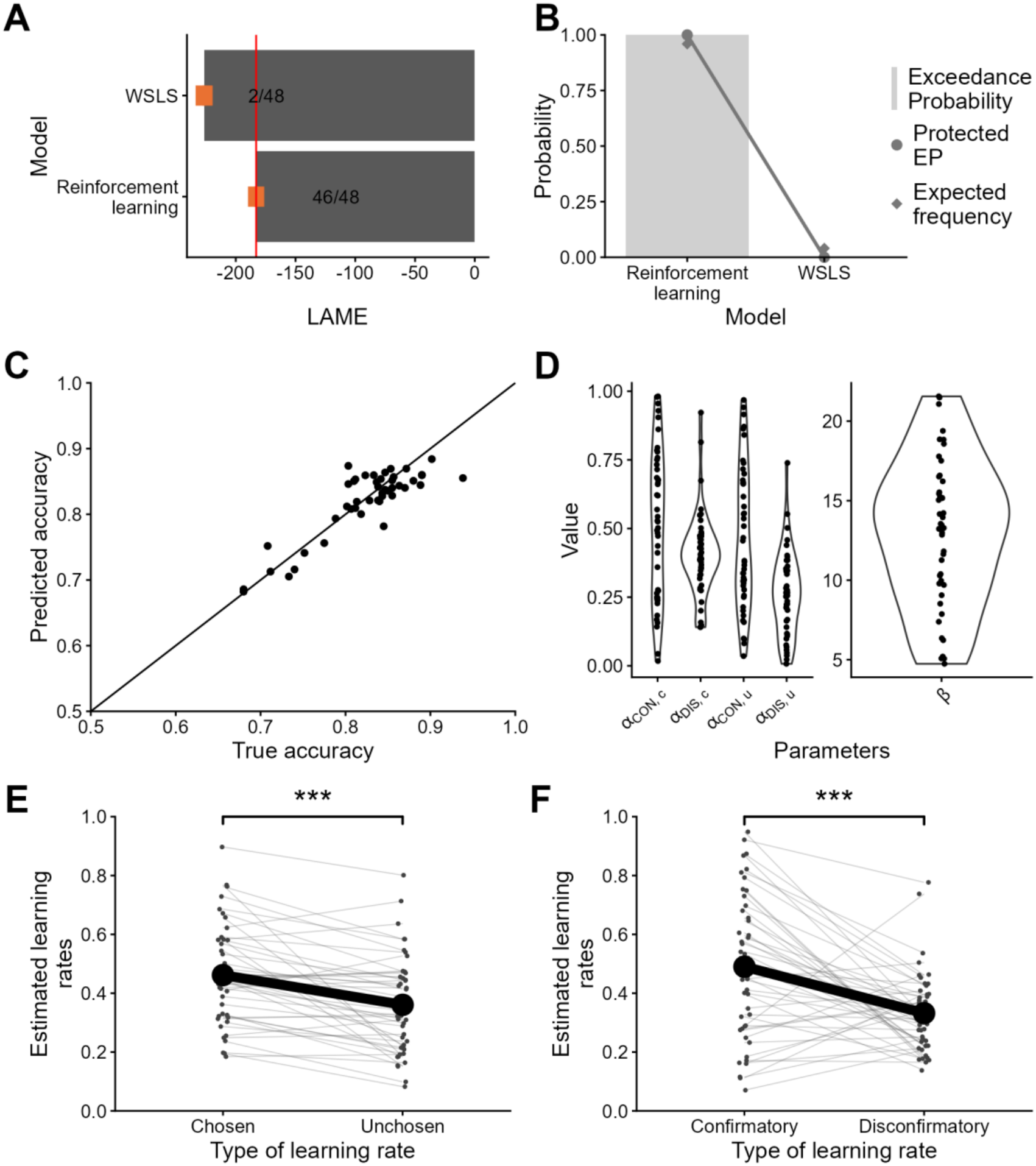
Reinforcement learning provides a better account of participants’ learning behaviour than the win-stay, lose-shift (WSLS) model. (A) Model comparison between the WSLS and reinforcement learning models based on the Laplace approximation of model evidence (LAME). The numbers indicate the number of participants (out of 48) for whom each model provided the better fit. The results favour the reinforcement learning model over the WSLS model. (B) Bayesian model comparison showing the exceedance probability, protected exceedance probability, and expected frequency for each model. All three measures provide strong evidence in favour of the reinforcement learning model. (C) The predicted average follow closely the empirical data. Each dot represents an observation, and the diagonal line indicates perfect correspondence between predicted and true accuracy. (D) Distributions of the estimated model parameters. The left panel shows the distributions of learning rates across chosen and unchosen options, separately for negative and positive prediction errors (chosen-ne *α_DIS_*_,*c*_, chosen-pe *α_CON_*_,*c*_, unchosen-ne *α_DIS_*_,*u*_, and unchosen-pe *α_CON_*_,*u*_). The right panel shows the distribution of the inverse temperature parameter (*β*). Participants show significantly higher learning rates for chosen than for unchosen options (*** p<.001) (E) and higher learning rate for confirmatory situation (positive prediction errors) compared to disconfirmatory situation (negative prediction errors) F. Thin grey lines connect individual participants’ estimates, while large black dots and the connecting line represent the group means.

### Modeling of the bandit choice

**Figure S13:**
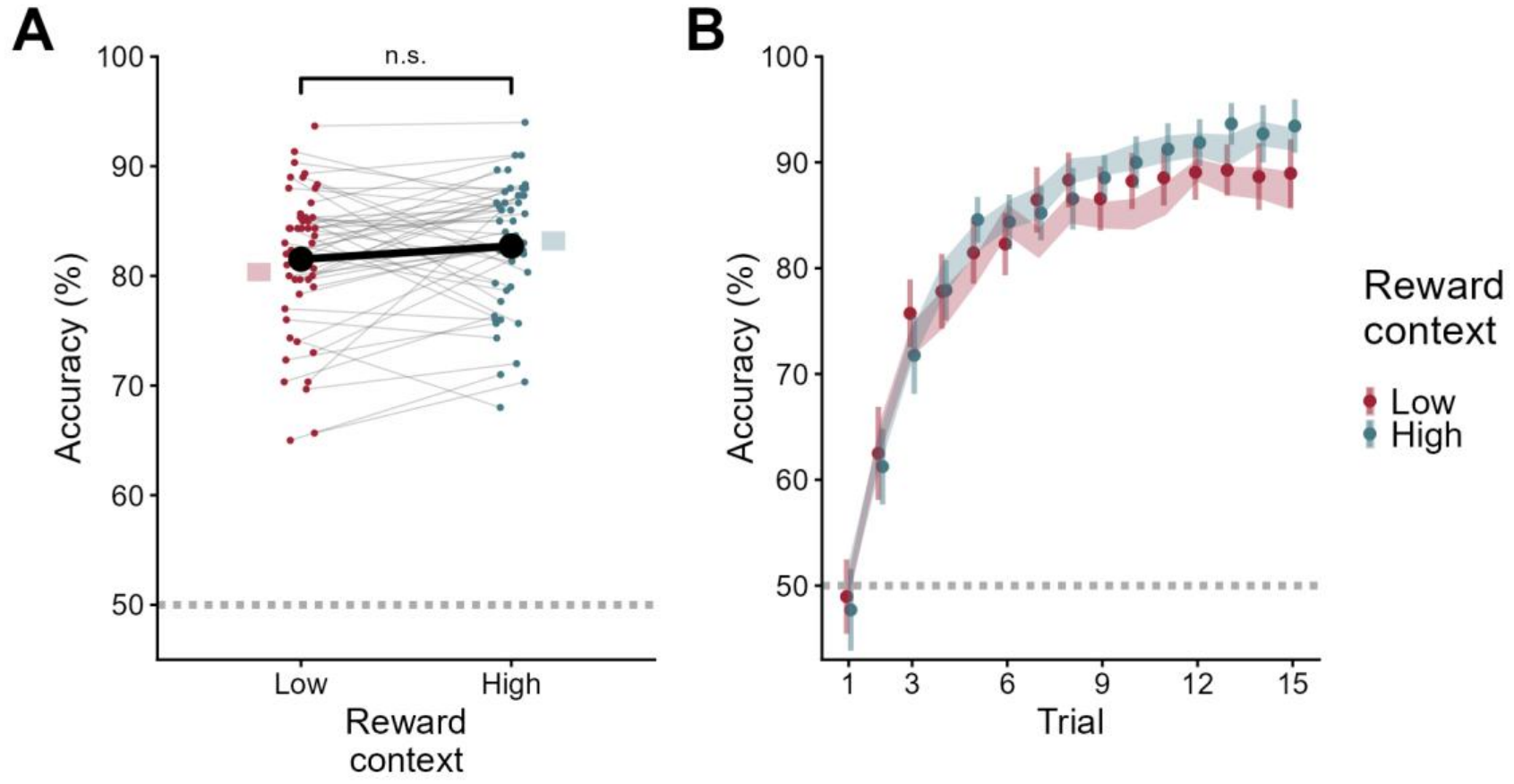
Perseveration still show the same accuracy pattern as the original model: Regardless of whether accuracy is measured as an average across trials **(A)** or on a trial-by-trial basis **(B)**, the perseveration model’s predictions (shaded areas) consistently indicate higher accuracy in the high-reward context than in the low-reward context. In **(A)**, dots represent individual participants’ average accuracy within each context, while black dots and connecting lines indicate the group-level average accuracy. In **(B)**, dots represent the average accuracy across participants for each trial and context. Error bars indicate the standard error of the mean (SEM). Shaded areas represent the model predictions for each context, with the corresponding standard errors.

#### Perseveration parameters

In the empirical data, we remarked that participants did not show a significant difference in accuracy despite the model did. It is possible that this discrepancy is explained by perseveration. In the low reward context, the reward for the incorrect option is higher, which could lead participants to stay longer than what is predicted by the model because of perseveration on this option. To test this hypothesis, we included in the choice model a perseveration parameter *ρ* ∈ [−5,5] that captures the tendency to repeat the previous choice. Specifically, the choice probability was defined as

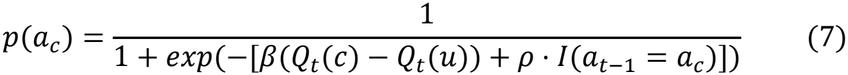

where *I*(*a_t_*_−1_ = *a_c_*) is an indicator function that is equal to 1 if the previous choice was the same as the current choice and 0 otherwise (Chakroun et al., 2020). Despite that the model including perserveration was favored by the BMC comparison (*pxp* = 1), the accuracy difference between contexts was still significant, *b* = 0.03, *t*(47) = 3.48, *p* = .001, CI95%[0.01; 0.04]. Consequently, we continued with the originally thought model.

## Experiment 2

### Section S3 - Response times

**Figure S14:**
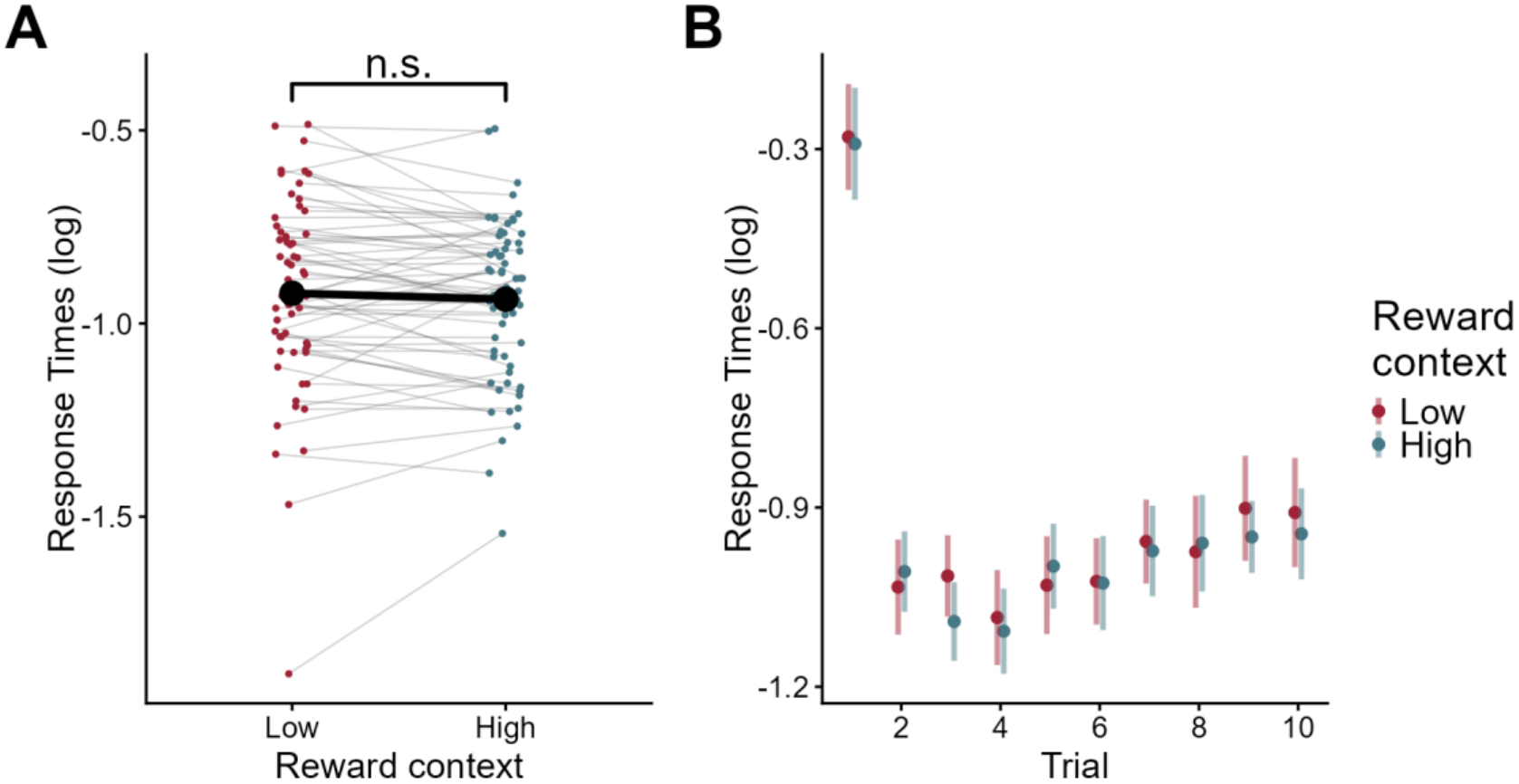
Response times are not affected by the context. **(A)** Response times are not significantly different between the high-reward context and the low-reward context. **(B)** As in experiment 1, response times does not interact with trial number but show a small cluster of significant difference. In **(A)**, the dots represent the average response time for each participant in a specific context, while the black dots and corresponding line represent the average response time. Each dots in **(B)** represent the average response time for a specific trial and context. The black line in **(B)** represents the significant cluster identified by the cluster-based permutation analysis. All error bars represent the standard error.

There were no significant differences in reaction times between the high-reward and low-reward contexts, *b* = -0.02, *t*(61) = -1.02, *p* = .31, CI95%[-0.05; 0.01]. We used a gamma model with a log link to model reaction times including trial as a predictor, and found that the interaction effect between reward context and trial was not significant *b* = -0.003, *z* = - 0.71, *p* = .47, CI95%[-0.01; 0.01]. Importantly, the interaction effect between trial and context on confidence remains significant when controlling for accuracy and reaction time, *b* = 0.44, *z* = 4.39, *p* < .001, CI95%[0.24; 0.64]. Note that reaction time was a significant predictor of confidence, *b* = -1.32, *z* = -6.7, *p* < .001, CI95%[-1.71; -0.94].

#### Estimation scale

**Figure S15:**
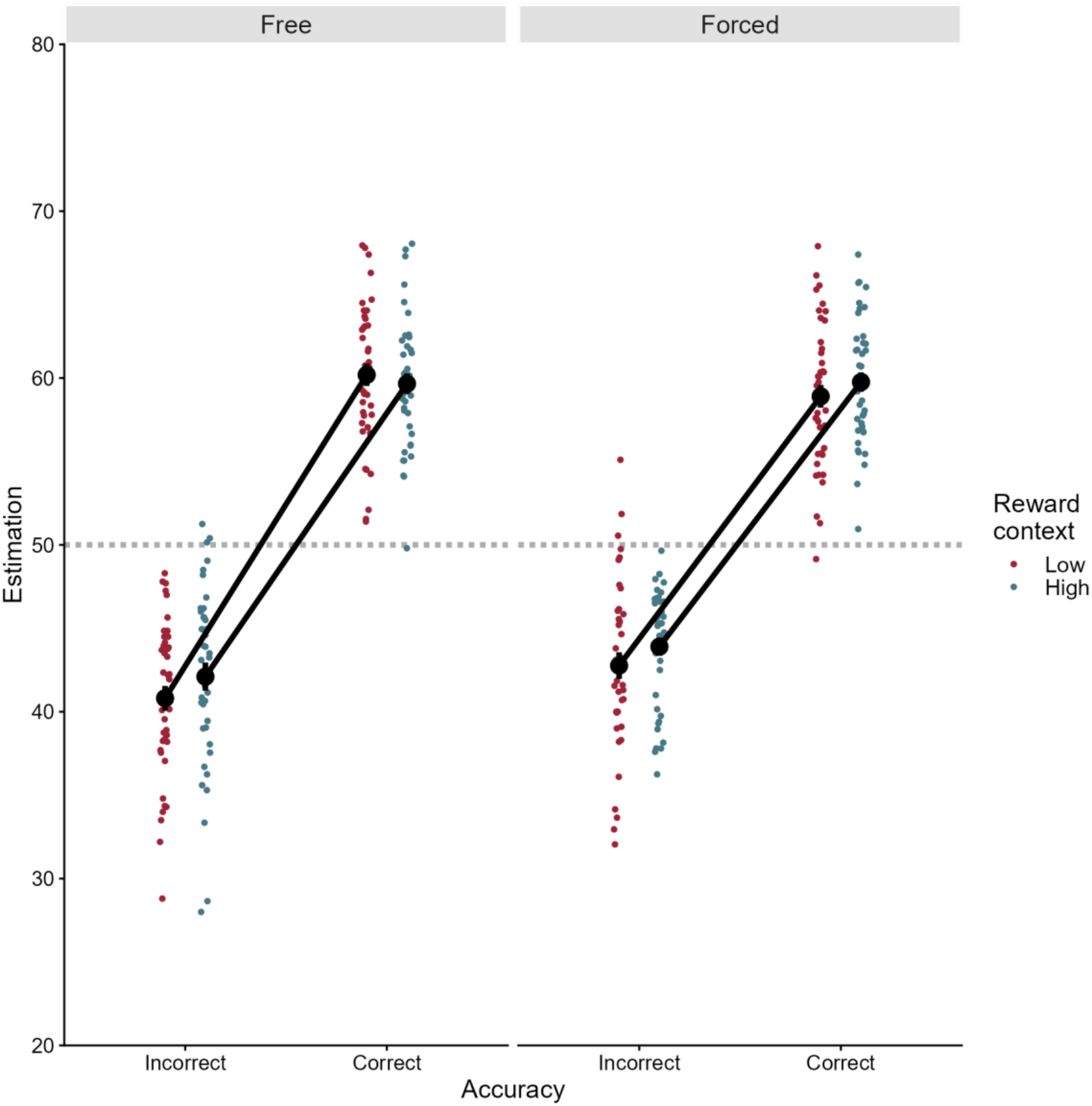
Context has an influence on the estimation scale only in forced choice trials: While the average estimation for free choice trials is not influenced by the context for both accuracy situation, the estimation in forced choice trials is higher in the high-reward context compared to the low-reward context. In both cases, the effect of the context does not interact with accuracy. Dots represent individual participants’ average estimation within each context and accuracy, while black dots and connecting lines indicate the group-level average estimation. Error bars indicate the standard error of the mean (SEM).

We asked participant to indicate their estimation of the option. The estimation was defined as the reward that they were expecting to obtained, ranging from 20 to 80. The estimation was asked twice for each option at random position in the block, on different trials, and independently of the choice. Estimations were asked from the 4th trial of each block to ensure participants possess enough information to rate the option. The analyses were run on 41 participants that showed a difference from correct and incorrect option for their estimation judgments.

In free choice-trials, the estimation was not significantly influenced by the context, *F*(1, 40) = 0.74, *p* = .40, 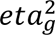 = .002, nor interacted significantly with accuracy, *F*(1, 40) = 3.69, *p* = .06, 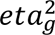 = .01. In the forced-choice trials, context had an influence on the estimation, *F*(1, 40) = 5.58, *p* = .02, 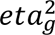 = .01, with higher estimation for the high context (*M* = 51.83, *SD* = 13.29) compared to the low (*M* = 50.83, *SD* = 13.84). This effect was independent of accuracy, *F*(1, 40) = 0.08, *p* = .78, 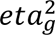 = .00.

### Modeling section of Experiment 2

#### Section – 4 Methods

##### Bandit choice modeling

The computational modeling followed the same procedure as in Experiment 1 with one exception. The hessian matrix needed for the LAME displayed negative determinant for the majority of the participants for the complete model (n = 41). Therefore, we used the BIC as a metric for model comparison on the likelihood:

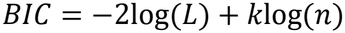

where *L* is the likelihood, *k* is the number of free parameters, and *n* is the number of observations. We obtained the likelihood by removing the prior from the LPP. Despite this change, we still obtained a very statisfying model recovery. The parameter recovery was also good despite a lower average correlation between the true and estimated parameters across the different free parameters (*r̅* = 0.76, *SD* = 0.09).

#### Confidence modeling

The computational modeling was identical to Experiment 1, except for the following. We first binned the continuous empirical confidence into 4 discrete categories to fit the confidence models. The breaks were set to have an equal amount of trials between each categories. Note that for the three participants with ties, we randomly assigned the values to the upper or the lower categories.

### Recovery

See procedure in the corresponding section of Experiment 1.

#### RL - Model recovery

**Figure S16:**
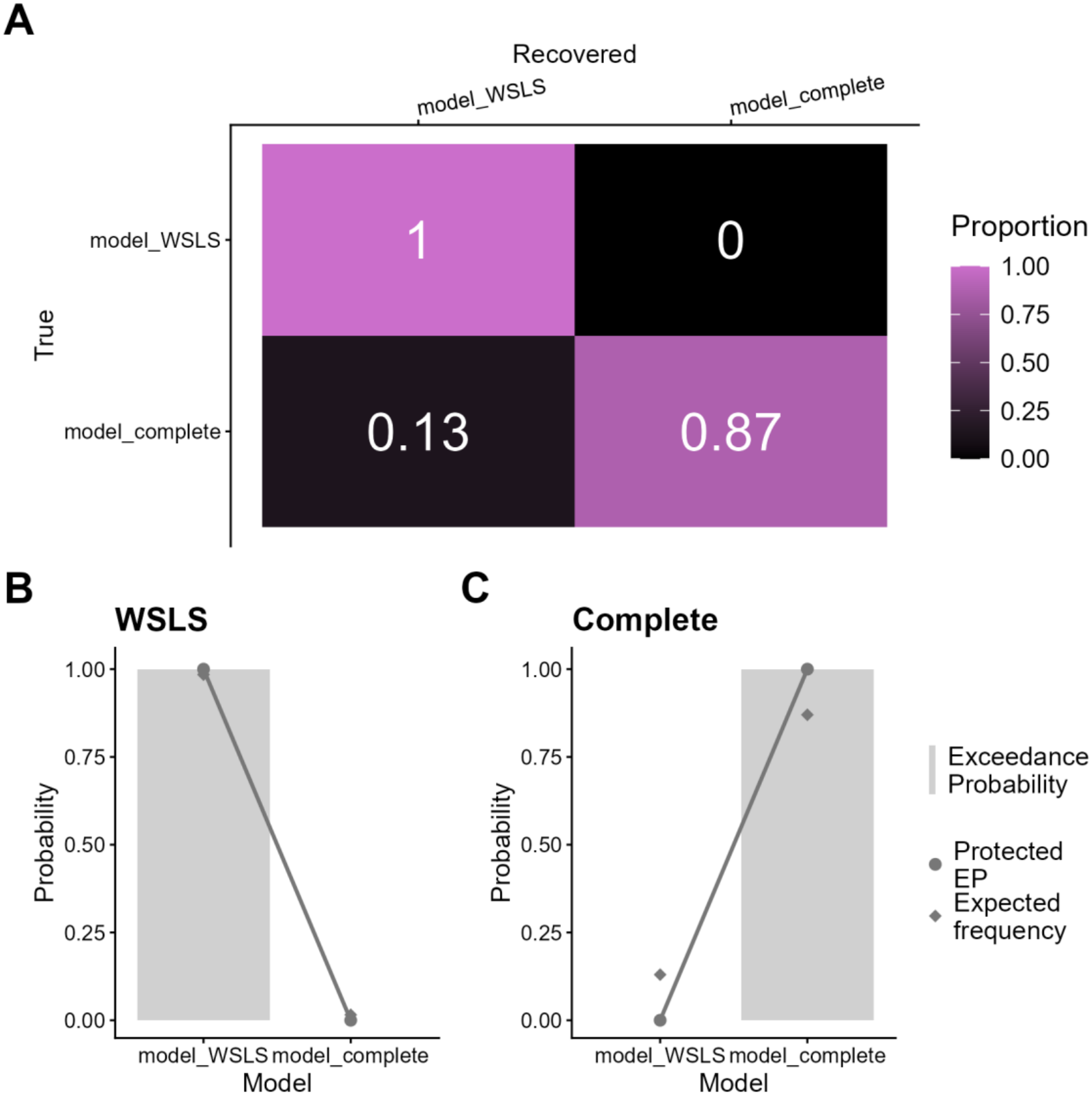
**(A)** Confusion matrix illustrating model recovery for the two-armed bandit task, comparing the reinforcement learning (RL) model and the Win-Stay-Lose-Shift (WSLS) model. The y-axis indicates the model used to generate the data, whereas the x-axis indicates the model used to fit the data. Color intensity represents the proportion of participants for whom each model was selected.**(B)** Bayesian model comparison results for data generated by the WSLS model (left) and the RL model (right), illustrating the relative evidence in favor of each candidate model. The model recovery is very good, suggesting that the model-fitting procedure can reliably distinguish between the two candidate models.

#### RL - Parameter recovery

See procedure in the corresponding section of Experiment 1.

**Figure S17:**
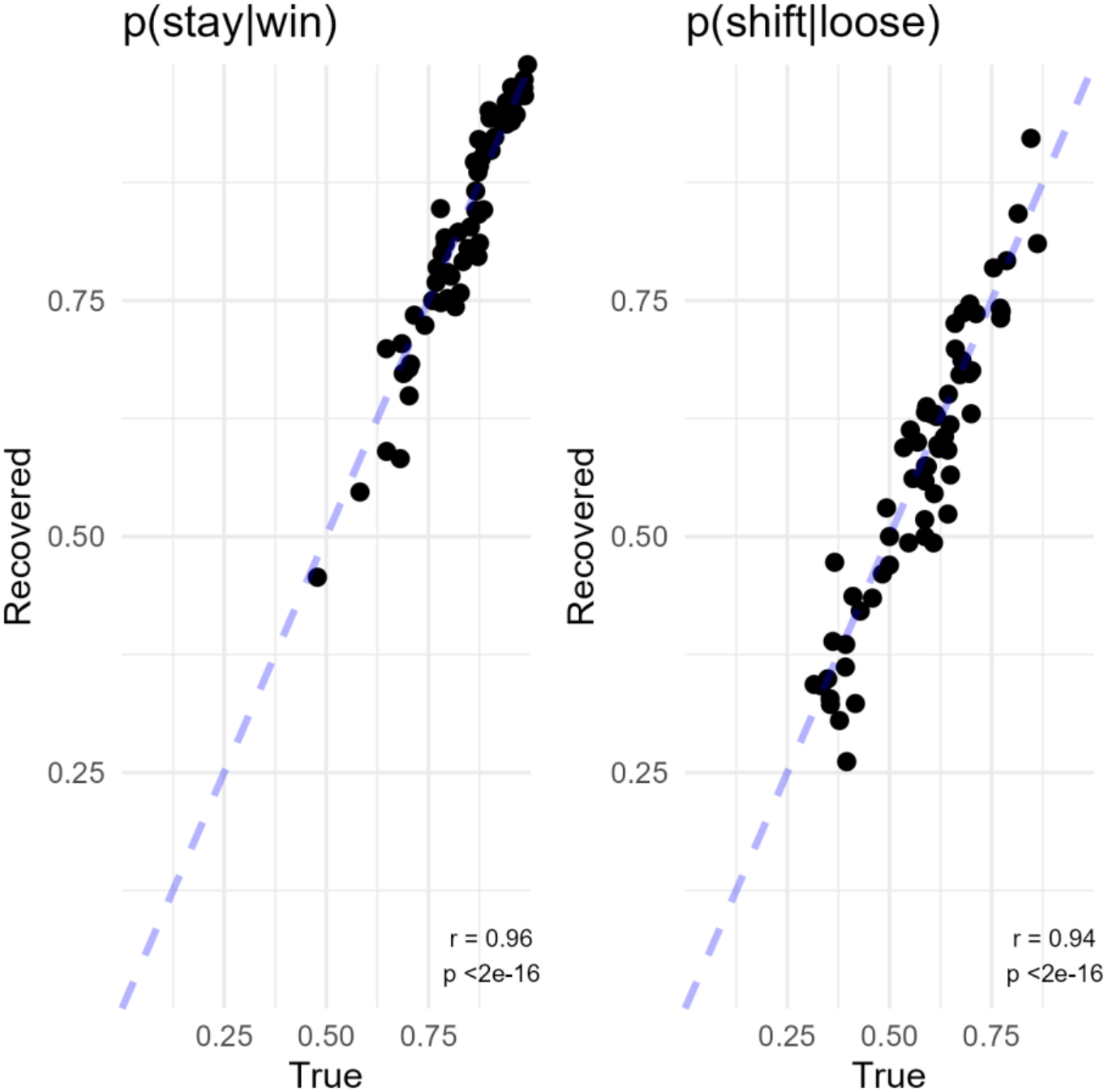
Parameter recovery for the WSLS model. The plots illustrate the relationship between the true and recovered parameter values for each parameter: (*p*(stay ∣ win)) (left panel) and (*p*(shift ∣ loose)) (right panel). Each point represents an individual observation, and the dashed lines indicate perfect parameter recovery. Both parameters show strong positive correlations between their true and recovered values (r = 0.94 and r = 0.96), indicating excellent parameter recovery.

**Figure S18:**
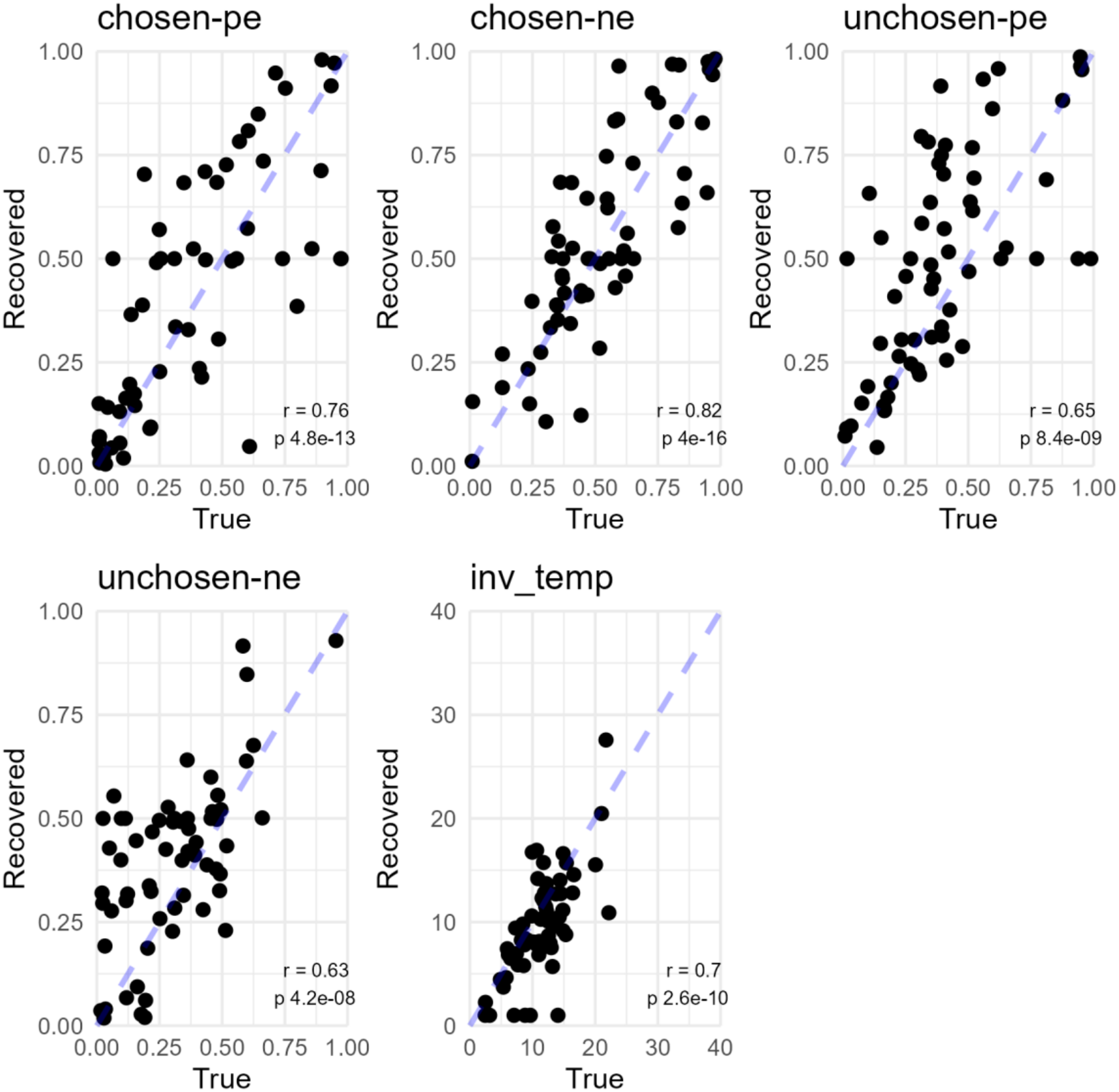
Parameter recovery for the reinforcement learning model. The plots illustrate the relationship between the true and recovered parameter values for each parameter: chosen-pe (*α_CON_*_,*c*_), chosen-ne (*α_DIS_*_,*c*_), unchosen-pe (*α_CON_*_,*u*_), unchosen-ne (*α_DIS_*_,*u*_) and the inverse temperature. Each point represents an individual observation, and the dashed lines indicate perfect parameter recovery. While the parameters show lower positive correlations between their true and recovered values compared to Experiment 1, the parameter recovery can be considered sufficient.

#### Confidence - Model Recovery

**Figure S19:**
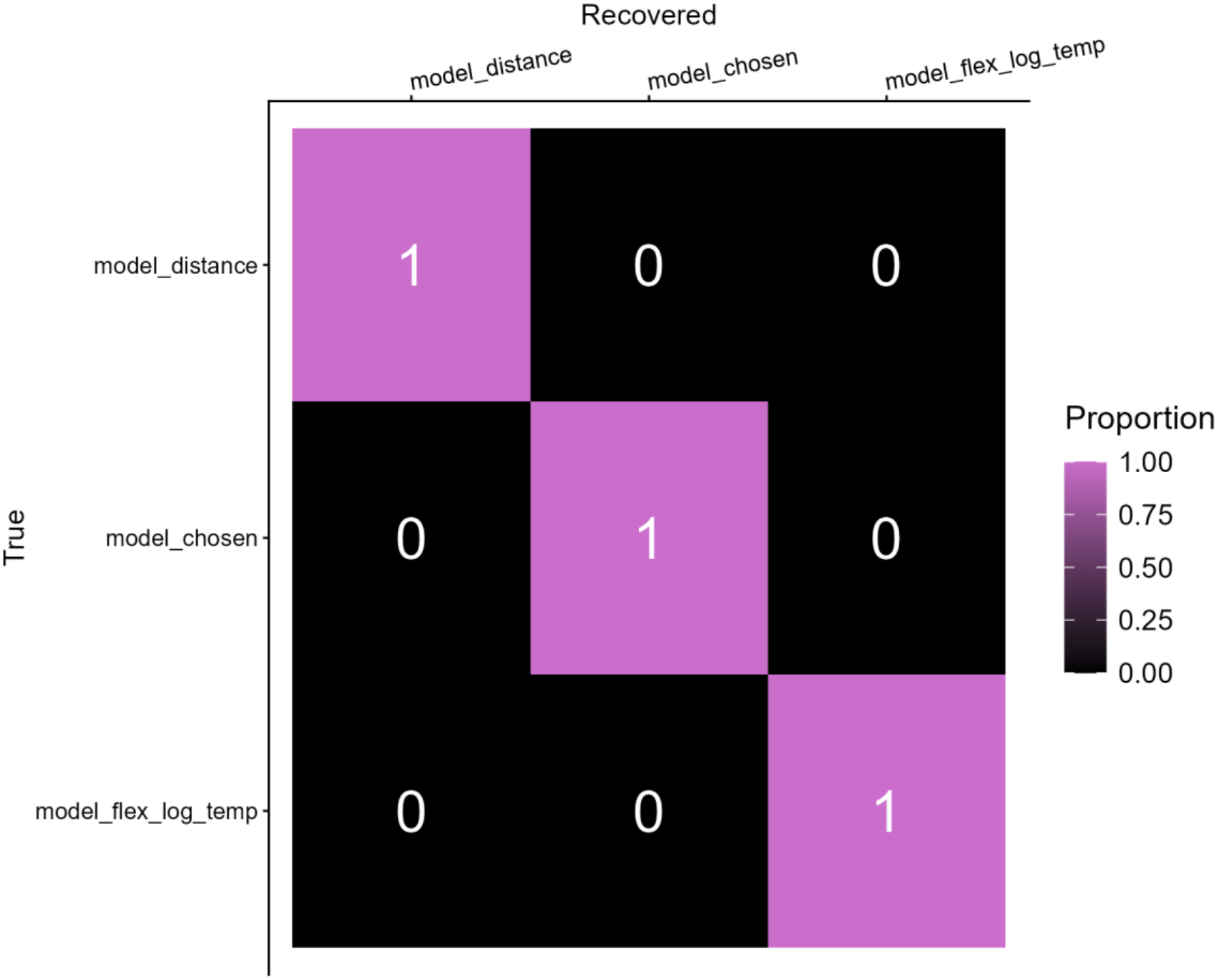
Confusion matrix for confidence model recovery: The confusion matrix illustrates the model recovery performance for the confidence modeling. The y-axis represents the model used to generate the data, whereas the x-axis represents the model selected when fitting the data. The color intensity indicates the proportion of simulation runs in which each model was selected. Overall, the confusion matrix indicates good model recovery, suggesting that the model-fitting procedure can reliably distinguish between the candidate models.

#### Confidence - Parameter recovery

**Figure S20:**
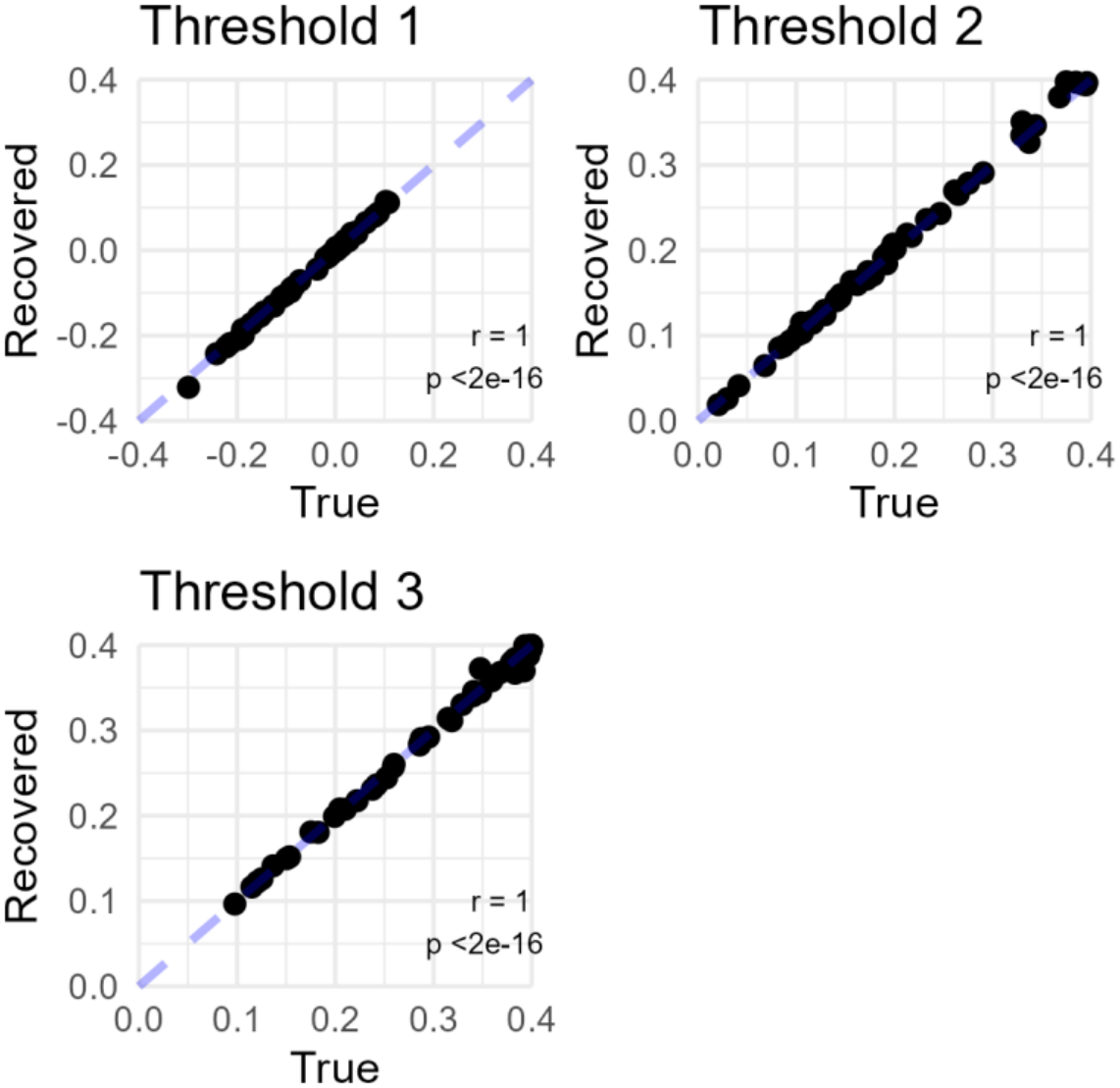
Parameter recovery for the difference model.

**Figure S21:**
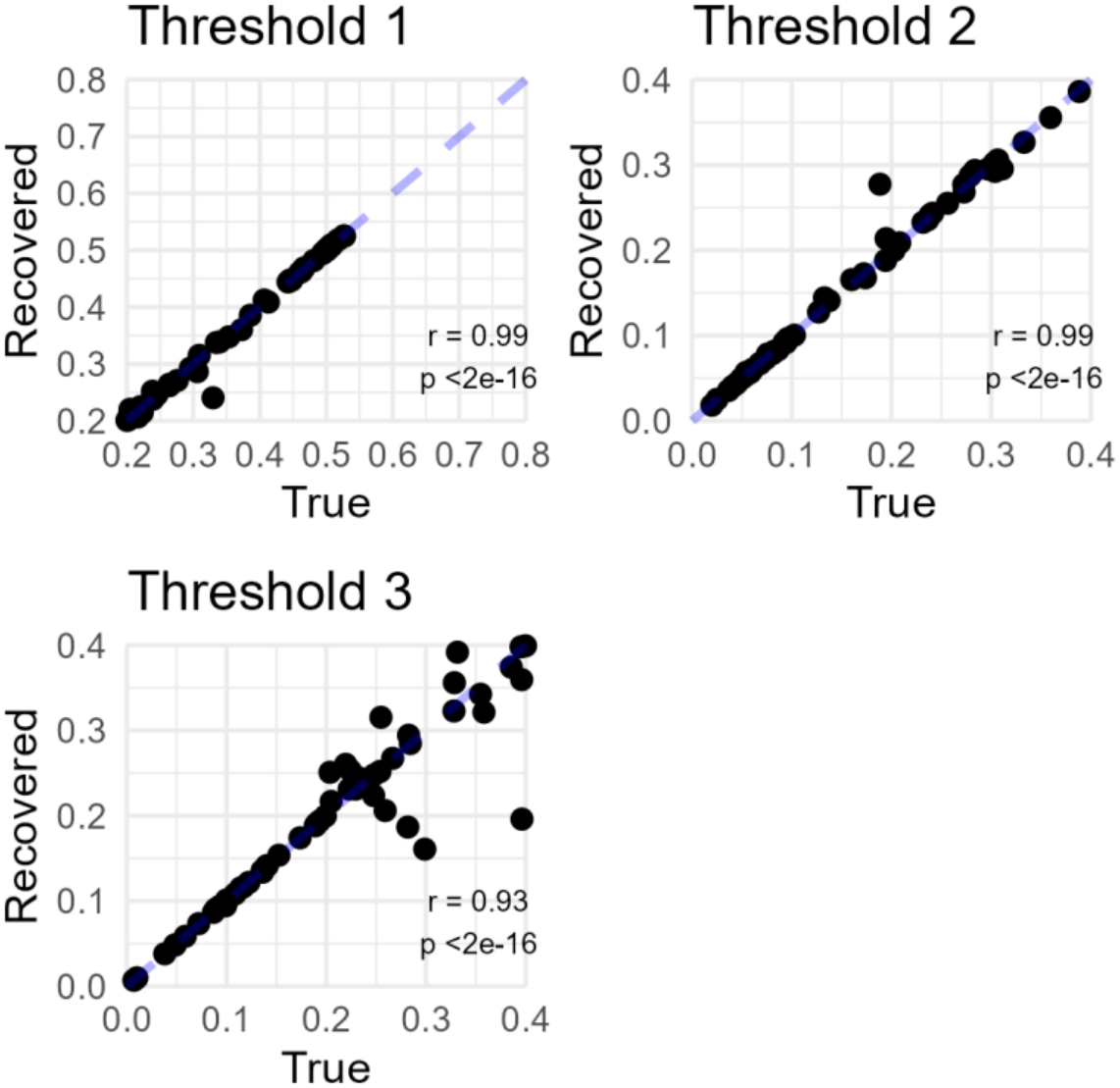
Parameter recovery for the choice-congruent model.

**Figure S22:**
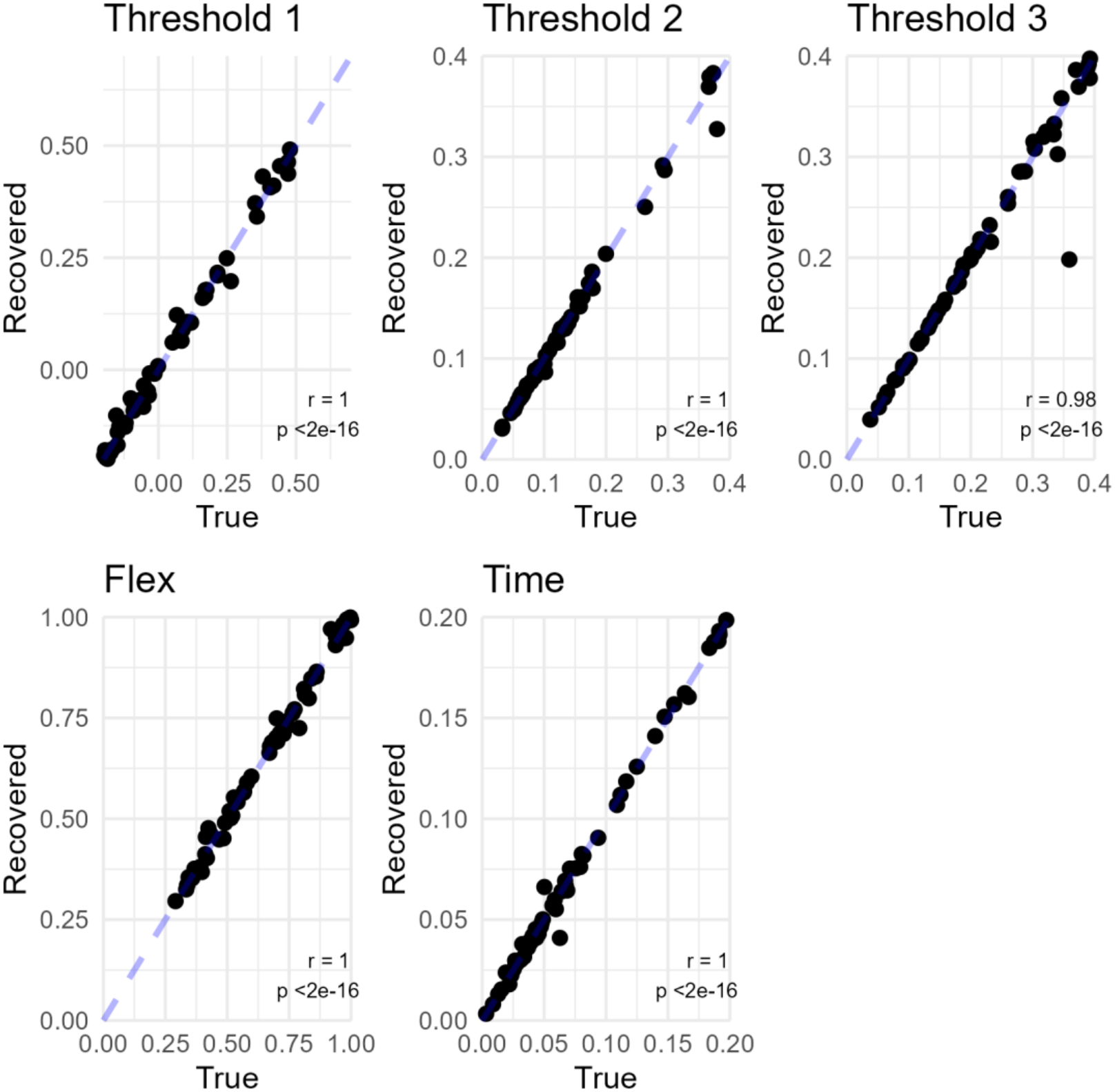
Parameter recovery for the flexible model.

### Section S5 - Results from modeling

#### Bandit choice modeling

**Figure S23:**
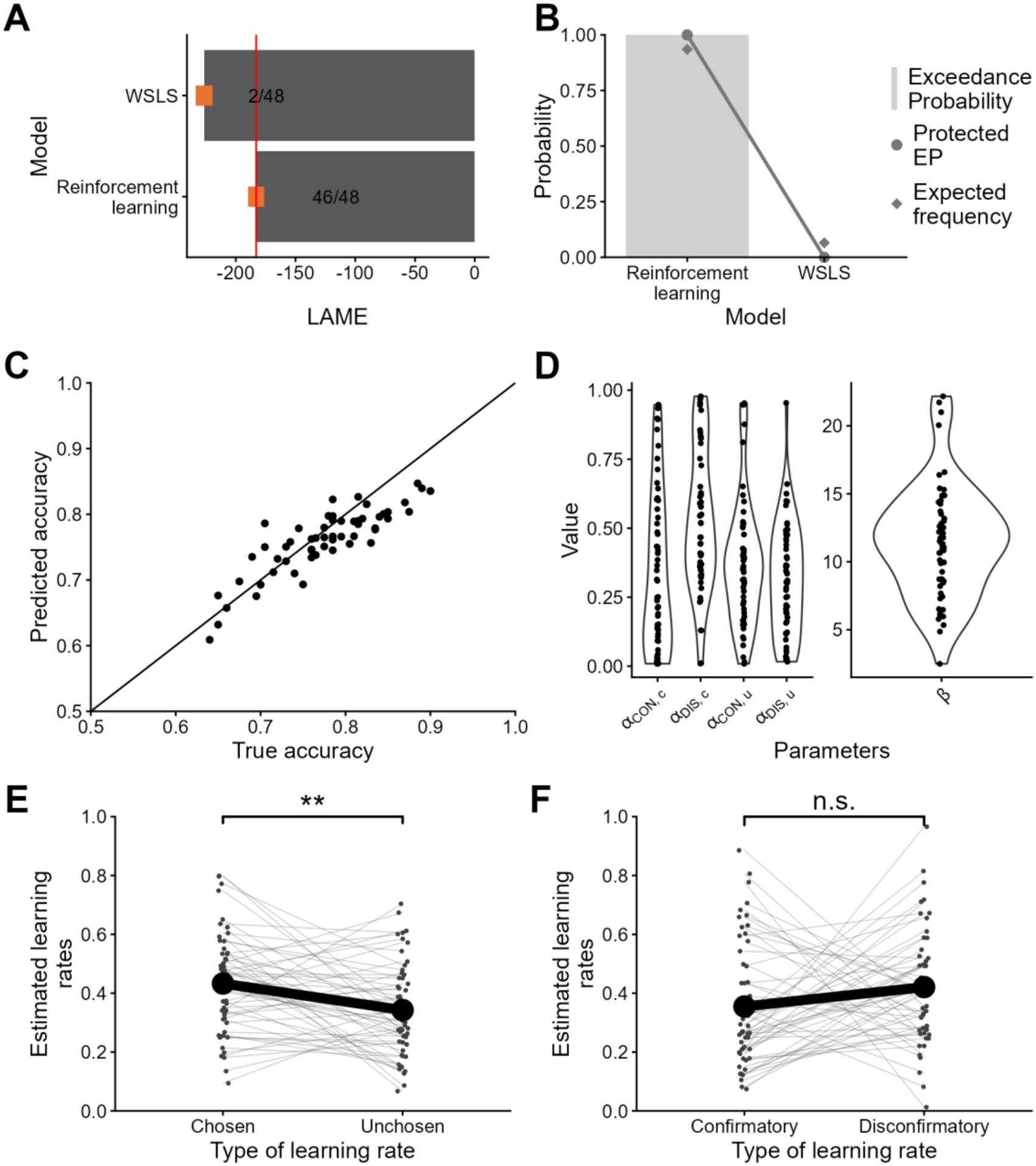
Reinforcement learning provides a better account of participants’ learning behaviour than the win-stay, lose-shift (WSLS) model. In experiment 2, model comparison between the WSLS and reinforcement learning models based on the Bayesian Information Criterion (BIC) also favors the reinforcement learning model over the WSLS model. It is the case both for the BIC values average (A) and the Bayesian model selection (B). The numbers in (A) indicate the number of participants (out of 62) for whom each model provided the better fit. (C) The predicted average follow closely the empirical data. Each dot represents an observation, and the diagonal line indicates perfect correspondence between predicted and true accuracy. (D) Distributions of the estimated model parameters. The left panel shows the distributions of learning rates across chosen and unchosen options, separately for negative and positive prediction errors (chosen-ne *α_DIS_*_,*c*_, chosen-pe *α_CON_*_,*c*_, unchosen-ne *α_DIS_*_,*u*_, and unchosen-pe *α_CON_*_,*u*_). The right panel shows the distribution of the inverse temperature parameter (*β*). Participants show significantly higher learning rates for chosen than for unchosen options (*** p<.001) (E) and higher learning rate for confirmatory situation (positive prediction errors) compared to disconfirmatory situation (negative prediction errors) F. Thin grey lines connect individual participants’ estimates, while large black dots and the connecting line represent the group means.

Data was excluded from participants whose data were best explained by WSLS model (n = 6). Compared to the first experiment, we replicated the higher learning rate for the chosen option, *b* = 0.09, *t*(55) = 3.31, *p* = .002, CI95%[0.04; 0.14], but not the confirmation bias, *b* = -0.07, *t*(55) = -1.6, *p* = .12, CI95%[-0.15; 0.02]. The linear correlation between the average model-predicted accuracy and the empirical accuracy was very high, *r*(54) = 0.86, *p* < .001, CI95%[0.77; 0.92].

#### Confidence modeling

**Figure S24:**
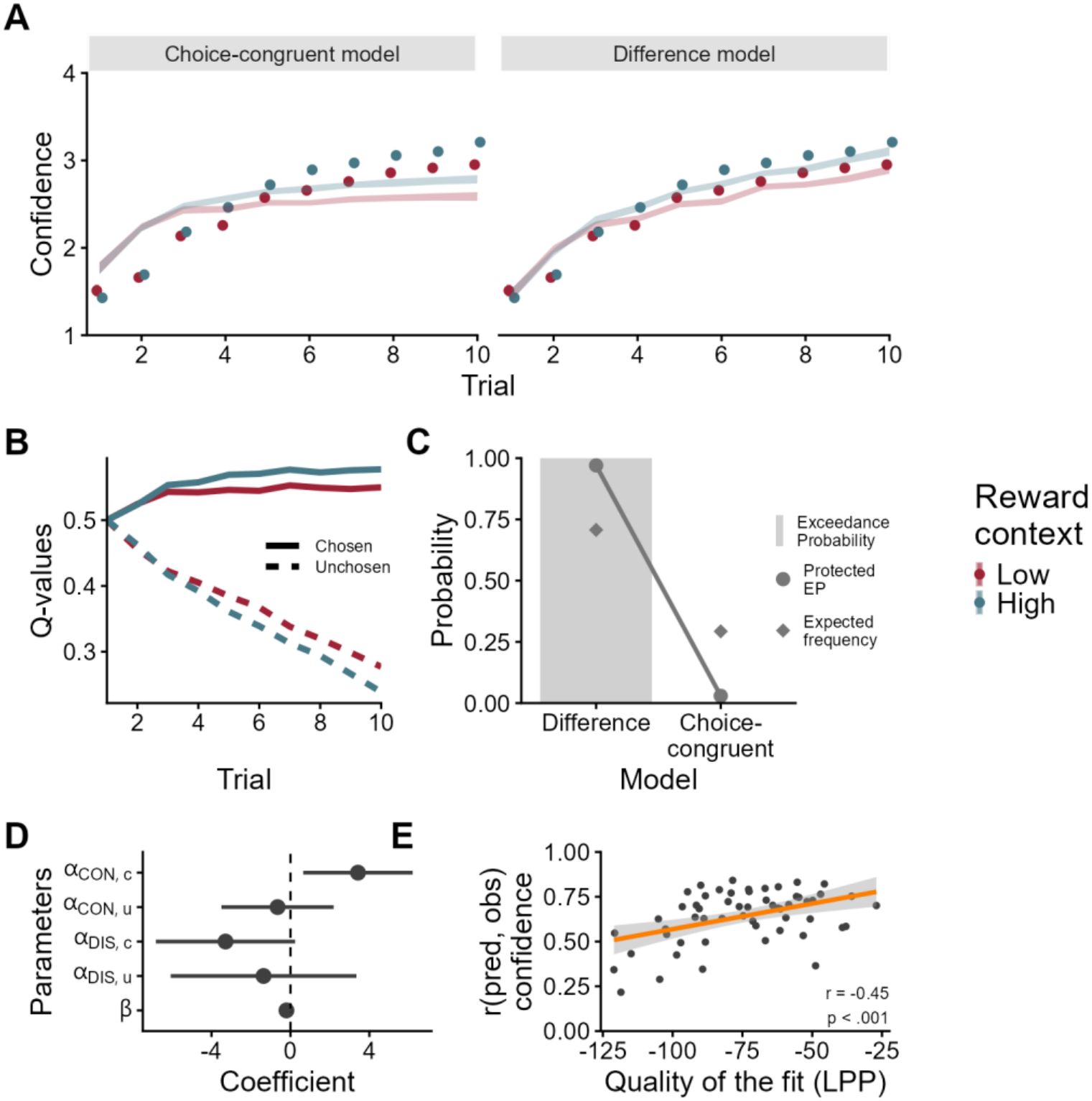
Reward context effects do not imply a specific confidence computation: **(A)** As in experiment 1, model predictions (as indicated by shaded areas) show that both the choice-congruent model and the difference model can capture the effect of reward context on confidence. **(B)** Q-values for the chosen and unchosen options as a function of trial number and reward context. We replicate that Q-values for the unchosen option show a reversal across contexts relative to the true generative means, being lower in the high-reward context. Solid lines represent Q-values for the chosen option, whereas dashed lines represent Q-values for the unchosen option. **(C)** The bayesian model comparison favored more strongly the difference model over the choice-congruent model. **(D)** Regression parameters of the winning confidence model by the best-fitting parameters of the bandit choice. Only the learning rate for the chosen option in confirmatory situation appeared to be a significant predictor. Positive values indicate that higher learning rates are associated with a greater likelihood of the choice-congruent model being selected as the winning model. **(E)** We replicated that the quality of the confidence fit, assessed by the correlation between predicted and observed confidence, is positively associated with the quality of bandit choice model performance. Each dot represents an individual participant, the orange line indicates the linear regression fit, and the shaded area represents the 95% confidence interval.

The difference model was more strongly favored, as indicated by a higher the protected exceedance probability (*pxp* = 0.97). The expected model frequencies were similar to those observed previously (difference model: 0.71). Compared with the first experiment, however, variability in model selection was less well explained by the parameter values, with a Tjur’s *R*^2^ of 28%. The learning rate for the chosen option in the confirmatory context was the only significant predictor of model selection (*b* = 3.42, *z* = 2.42, *p* = .02, CI95%[0.84; 6.53]).

To run the analyses, we selected the best-fitting model for each participant based on the BIC. Note that one participants had a similar BIC for both confidence models, and was therefore assigned a random model for the analysis. The correlation between observed and predicted confidence was high ((*M* = 0.64, *SD* = 0.15)). Consistent with the findings of the previous experiment, the quality of the bandit-choice fit significantly predicted variability in confidence-fit quality, as assessed by the correlation between observed and predicted confidence (*r*(54) = 0.45, *p* < .001, CI95%[0.21; 0.63]). However, bandit-choice fit quality did not significantly predict which confidence model was selected (*b* = -0.01, *z* = -0.96, *p* = .33, CI95%[-0.04; 0.01]).

