## Supplementary material for "Increasing overall reward induces confidence – accuracy dissociations in reinforcement learning without biased confidence computations": Preregistration deviations

Table S1

| # | Details | | Original Wording | Deviation Description | Reader Impact |
|---|---|---|---|---|---|
| 1 | Type | Analysis | “For the empirical data, we will use mixed-effects models to test our hypotheses. First, we will evaluate whether confidence is influenced by context and trial number through a linear mixed-effects regression model (confidence ~ context * trial_number + (1+random_structure)), addressing H1 and H2.” | In addition of using a mixed-effects model including both context and trial number, we performed a t-test on the average difference between contexts. Including trial number as a continuous predictor in the mixed-effects model did not allow us to directly estimate the overall effect of reward context that we wanted to test. | We think that this should not have any impact on readers. |
| | Reason | Plan not possible | | | |
| | Timing | After data access | | | |
| 2 | Type | Analysis | “If the main effect of context is significant on accuracy (indicating H3 is false), we will explore H5 by examining the effect of the context on confidence while controlling for accuracy.” | Although the effect of context on accuracy was not statistically significant, we still controlled for accuracy when testing H5 because H4 was significant. | Including accuracy as a covariate may affect the estimated effect of context and its statistical significance. This analysis therefore provides a more controlled assessment of the relationship between context and confidence. |
| | Timing | After results known | | | |
| | Reason | New knowledge | | | |
| 3 | Reason | New knowledge | “through a linear mixed-effects regression model” | We used beta mixed-effects models instead of linear mixed-effects models because the observed data substantially violated the distributional assumptions of the original models. | This change affects the statistical model used to estimate the effects. The beta mixed-effects models were selected to better accommodate the distributional properties of the data. |
| | Timing | After results known | | | |
| | Reason | New knowledge | | | |
| 4 | Type | Analysis | “we will use a logistic generalized linear mixed-effects model to predict the correctness of responses” | We additionally included an AR(1) autocorrelation structure in all models to account for potential temporal dependencies between residuals from consecutive trials. | Accounting for temporal dependencies may affect the estimated uncertainty and statistical significance of the effects. This adjustment was intended to better account for the temporal structure of the data. |
| | Reason | New knowledge | | | |
| | Timing | After results known | | | |

Table S2

| # | Details | | Original Wording | Deviation Description | Reader Impact |
| --- | --- | --- | --- | --- | --- |
| 1 | Type | Analysis | “Clusters will be defined as sequences of consecutive trials showing a significant effect in the same direction (thresholded at $p < .01$).” | We changed the significance threshold from $p < .01$ to $p < .05$ after realizing that we had initially misinterpreted the procedure described by Maris and Oostenveld (2007). | This change may affect the identification of significant clusters. However, the decision to change the threshold was not based on the observed results. |
| | Reason | Typo/Error | | | |
| | Timing | After results known | | | |
| 2 | Type | Analysis | “For the estimation scale,…” | Due to concerns about the validity of the estimation scale, we decided to report the analyses concerning hypotheses related to this scale only in the supplementary materials. | The results concerning the estimation scale should be interpreted with caution, given the concerns about the validity of the scale. |
| | Reason | New knowledge | | | |
| | Timing | After results known | | | |
| 3 | Type | Analysis | “- Participants who do not show a difference between correct and incorrect options for their estimation judgment”. | Because the estimation scale was not analysed in the main manuscript, we did not apply this exclusion criterion. | This deviation does not affect the analyses reported in the main manuscript. However, it means that the exclusion criterion specified in the preregistration was not applied. |
| | Reason | Typo/Error | | | |
| | Timing | After results known | | | |
